# Confident but misplaced: a model-free ruler for post-translational modification placement by AI structure predictors

**DOI:** 10.64898/2026.11.26.769521

**Authors:** Shavkatjon Qoshimboyev, Jamoliddin Razzokov

## Abstract

AI structure predictors accept post-translationally modified residues. However, it is unknown whether they place the added atoms where crystallography finds them and whether their confidence reveals errors. We built a ruler from experiment alone that marks how closely independent crystals agree and how far off a model-free guess is. We evaluated four predictors on 173 modified sites released after their training cut-offs: the all-atom models Boltz-2, Chai-1 and AlphaFold 3, and RareFold, which treats modified residues as extra types. For oxidised cysteine and methionine, the three all-atom models placed the outer atoms of neighbouring unmodified side chains almost exactly. The added oxygens, in contrast, typically lay between crystal agreement and the guess. About one site in three had a wrong, sterically plausible rotamer, unsupported by the electron density at most sites. RareFold did worse than the guess, misplacing ordinary side chains too. Even at high residue confidence (pLDDT ≥ 90), about a quarter to a third of the all-atom oxidation placements were wrong by more than 2 Å. More generated structures contained the correct rotamer more often, but the models’ ranking did not select it. A replication set of 19 proteins, specified before any prediction, reproduced the excess error of the added atoms over neighbouring side chains in all three models, although AlphaFold 3 erred less. Methyl-lysine, from only six proteins, showed the same pattern, whereas for pyridoxal-lysine AlphaFold 3 stayed accurate and Boltz-2 failed in both sets. High pLDDT therefore does not verify a modified side chain.

## 1. Introduction

Oxidation of cysteine and methionine is a post-translational modification (PTM) that is central to redox signalling and to oxidative damage. The function of this modification depends on where the added oxygen atoms point. For example, the stability and reactivity of a cysteine sulfenic acid depend on its hydrogen-bonding partners and on nearby thiols [1]. Methionine sulfoxide exists as two diastereomers that are reduced by different enzymes [2]. Several AI structure predictors now accept such modified residues as input, and we evaluate four of them. Three are all-atom models: AlphaFold 3 [3], the reference all-atom model, and the open models Boltz-2 [4] and Chai-1 [5]. They describe a modified residue by its chemistry in the Chemical Component Dictionary (CCD) [6] and build on the all-atom approach of RoseTTAFold All-Atom [7] and Boltz-1 [8]. Other implementations, such as Protenix [9], share this design. The fourth model, RareFold, instead extends its alphabet of residue types to 49, so that each supported modified residue is a residue type of its own [10]. Models of this kind are already used for design [11,12].

However, the accuracy of these models for modified residues has been reported only as summary values, if at all. AlphaFold 3 placed about 51 % of 40 modified-residue clusters within 2 Å [3], and RoseTTAFold All-Atom placed 46 % within 2.5 Å [7]. RareFold reports the side-chain RMSD (root-mean-square deviation) for each modification type [10]. Boltz-2 and Chai-1 report no accuracy for modified residues. Independent benchmarks of all-atom predictors have focused on ligands, peptides and complexes [13–18]. The authors of the largest benchmark of cofolding, that is, the joint prediction of a protein and its ligands, name modified residues explicitly as a task where data are especially limited and fair assessment is particularly needed [13]. Most automated benchmarks exclude proteins with modified residues, although such proteins are common (18 of 371 protein–ligand complexes in one curated set) [19]. The CAMEO (Continuous Automated Model EvaluatiOn) assessment notes that its local distance difference test (LDDT) covers PTMs only implicitly and is dominated by contacts between standard residues. It therefore calls for PTM-sensitive scores and for independent assessment of model quality estimates [20].

Studies that evaluate PTMs directly have examined phosphorylation at the backbone level [21,22], PTM recognition in chromatin [23], fluorescent-protein chromophores [24], application areas of AlphaFold 3 [25] and PTMs near drug-binding sites, where the authors note that judging accuracy would need a much larger benchmark [26]. Others have examined non-canonical cyclic peptides [27]. A curated PTM rotamer library was compared with AlphaFold 3 on three examples [28], and redox states of cysteine were modelled in two peroxiredoxins [29]. Meanwhile, the packing of canonical (unmodified) side chains in the post-AlphaFold era is known to be accurate but not solved [30–32], and predicted models are best treated as hypotheses [33]. We found no benchmark of how predictors place the added atoms of oxidised cysteine and methionine. We also found no estimate of how precisely experiment itself reproduces these atoms, and no control that separates errors specific to the modification from general errors of side-chain packing.

To address this gap, we asked four questions. First, do current predictors place the added atoms of a modified residue as accurately as experiment can reproduce them? Second, is their error specific to the modification, or is it inherited from general side-chain packing? Third, does their confidence indicate when the placement is wrong? Fourth, if they fail, do they generate the correct conformation and rank it low, or do they never generate it? To answer these questions, we treated the problem as one of measurement and built a ruler from experimental structures alone. The ruler has three marks, each expressed as an RMSD of the added atoms. The noise floor is the RMSD between two independent crystal structures of the same site, that is, how precisely experiment reproduces the added atoms. The oracle is the RMSD of the closest conformation in a library of earlier structures. It shows how well a method could do by choosing the right conformation from that library. The model-free guess is the RMSD of the most common conformation in the library, placed on the residue without any prediction.

We then placed the four predictors on this ruler under equal conditions. All models received identical inputs, and every threshold was fixed before measurement. Neighbouring canonical side chains, matched for the position of the atoms along the side chain, served as a control. We also checked the crystal reference against the electron density, tested the physical validity of the predicted atoms and analysed the models’ confidence. Because the reference is the crystal structure, we measured modified residues as crystallography observes them, whatever their origin. Many oxidised cysteines and methylated lysines in the PDB arise during sample preparation or data collection rather than in the cell. We found that the three all-atom models reproduce the surroundings of a modified residue almost exactly but place its added atoms in the wrong rotamer at 29–41 % of oxidation sites, with high residue confidence (Fig. 1). Each all-atom model draws several candidate structures (samples) from one random seed. The correct rotamer is rarely among these samples, and when additional seeds produce it, the models’ own ranking does not select it.

**Figure 1.**
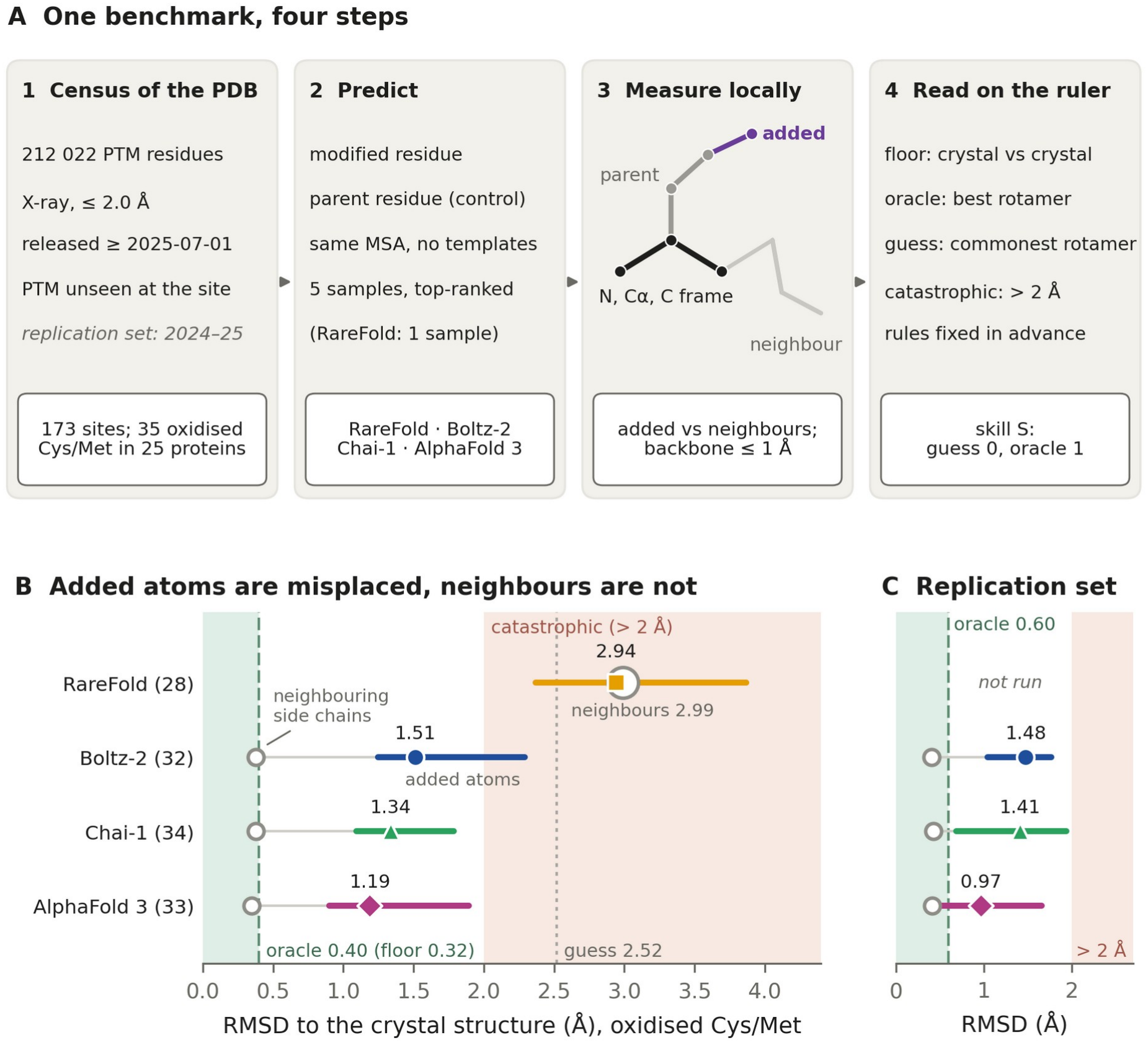
The benchmark at a glance. (A) Every PDB site that passes the filters is predicted by four models and measured in a local frame against a ruler built from experiment alone, with the parent residue predicted as a control (at every site by RareFold and Boltz-2, at the oxidation sites by Chai-1 and AlphaFold 3); a replication set released in 2024–2025 was predicted with the three all-atom models and measured in the same way (Section 4.6). (B) Hold-out set, oxidised Cys/Met: added-atom RMSD per model (coloured marker, site median; bar, 95 % UniProt-clustered confidence interval; number of sites in parentheses) and the median RMSD of the matched distal atoms of canonical neighbours in the same proteins (open grey circle; for RareFold, 2.99 Å, drawn as a ring around its marker). Shaded: up to the oracle (0.40 Å, near the experimental floor of 0.32 Å) and catastrophic (> 2 Å); dotted line, the guess (2.52 Å). (C) The same measures for the replication set of cysteine sulfenic acid (CSO) and sulfinic acid (CSD) sites, on its own axis with its own oracle (0.60 Å); site medians as in Table S25, whereas Table 3 gives UniProt-level medians. RareFold was not run on this set.

## 2. Results

### 2.1 Experiment sets the ruler: a near-correct rotamer almost always exists

To judge a prediction, we first needed to know how precisely experiment fixes the added atoms of a modified residue. We therefore compared independent crystal structures of the same modified site. For each pair, we superimposed the backbone atoms of the residue itself (N, Cα and C) and computed the RMSD of the added atoms. Pairs whose surrounding backbone (±5 residues) differed by more than 0.5 Å were set aside. The median of this RMSD, the noise floor, differed by an order of magnitude between modification types (Fig. 2A). Small, rigid modifications agreed to 0.18–0.32 Å between crystals. They include pyroglutamate (PCA) and the oxidised forms of cysteine and methionine: cysteine sulfenic acid (CSO), cysteine sulfinic acid (CSD), cysteine sulfonic acid (OCS) and methionine sulfoxide (MHO). In contrast, long lysine modifications, such as dimethyl-lysine (MLY), trimethyl-lysine (M3L) and acetyl-lysine (ALY), agreed only to 0.8–2.0 Å.

**Figure 2.**
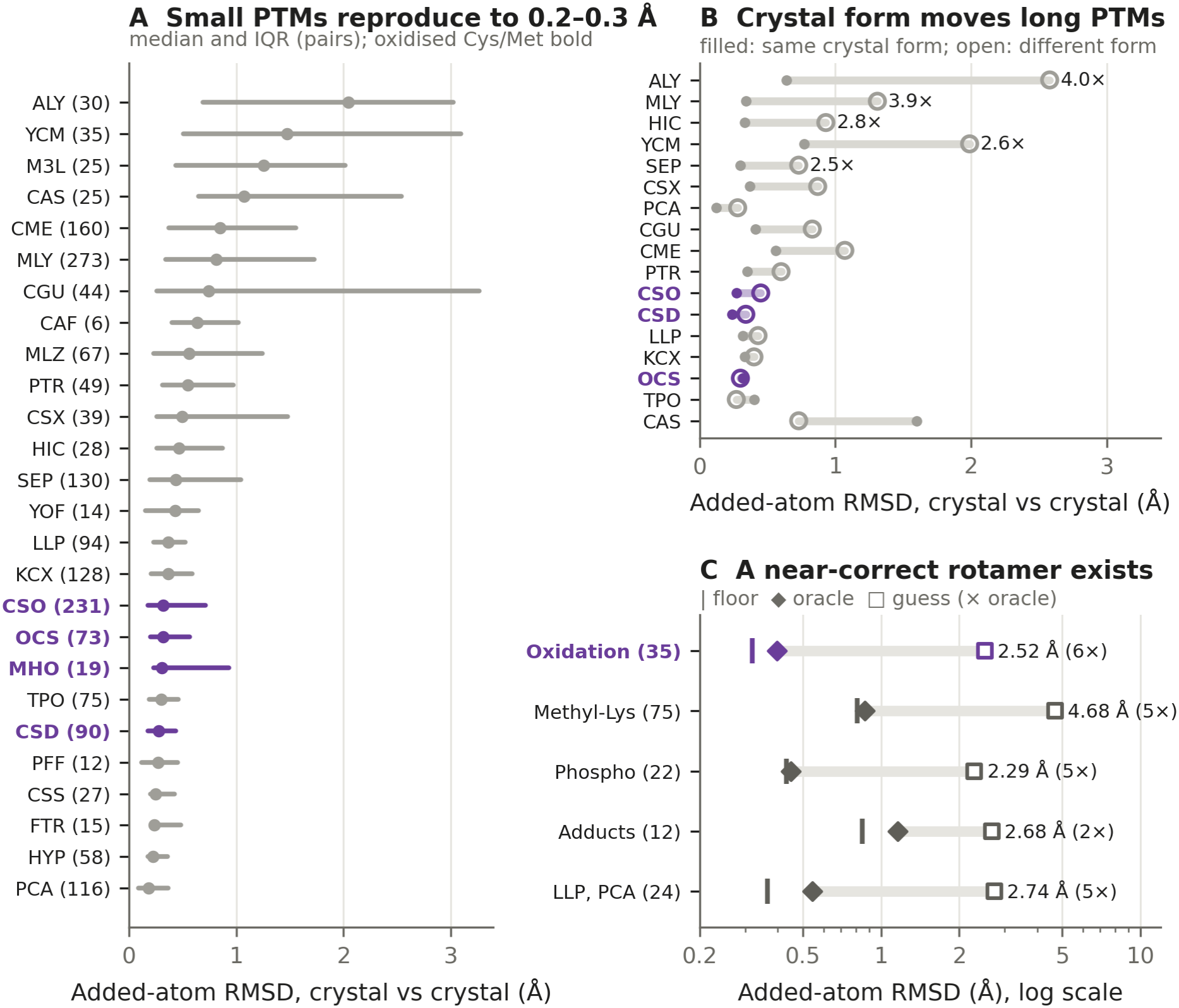
Experiment sets the ruler. (A) Added-atom RMSD between independent crystal structures of the same site, per PTM code (median and interquartile range), for pairs whose ±5-residue backbones agree within 0.5 Å (1 863 pairs; number per code in parentheses); oxidised Cys/Met in bold. (B) The same for pairs from the same versus different crystal forms (codes with at least ten pairs of each, which excludes MHO); fold-changes of 2.4 or more are labelled; the reversed rows of S-(dimethylarsenic)cysteine (CAS) and phosphothreonine (TPO) are not significant (Table S2). (C) Noise floor (experimental pairs), pre-cut-off oracle rotamer and model-free guess (library evaluated at the hold-out sites) for the classes of Table 2, number of hold-out sites and the guess as a multiple of the oracle in parentheses; logarithmic axis. Panel C is the model-free ruler: it uses every hold-out site of a class, before the backbone check and completeness rule applied to each model’s prediction, so it can differ from Table 2, most for phosphorylation (22 sites here, oracle 0.45 Å and guess 2.29 Å, against 3–7 sites passing the backbone check and 2 × oracle = 0.57 Å in Table 2).

Most of this spread appears to reflect the crystal environment, consistent with the known effect of lattice contacts on side-chain conformation [34,35]. Within one crystal form, that is, the same crystal lattice, dimethyl-lysine agreed to 0.34 Å (n = 111 pairs) and acetyl-lysine to 0.64 Å, compared with 1.31 and 2.58 Å between different crystal forms. Over all modification types, the noise floor was 0.32 Å within a crystal form and 0.55 Å between forms (p = 3 × 10⁻²⁵; Fig. 2B, Table S2). By contrast, oxidised cysteine and methionine agreed almost equally well within and between crystal forms (0.28 and 0.36 Å).

For oxidised cysteine and methionine, the oracle (0.40 Å) lies close to the noise floor of these modifications over all crystal pairs (0.32 Å), whereas the model-free guess (2.52 Å) is about six times worse than the oracle (Fig. 2C). A near-correct rotamer is thus almost always present among earlier structures, and the task of a predictor is to select it. On this ruler, a prediction with an added-atom RMSD near 0.40 Å is as accurate as the best choice available in the library, and one near 2.52 Å is no better than the guess.

### 2.2 All-atom models build the neighbourhood almost exactly and choose the wrong rotamer for the added atoms

We began by evaluating the four predictors on the ruler for oxidised cysteine and methionine (Table 1, Fig. 1B). Side chains were evaluated only where the predicted local backbone agreed with the crystal structure within 1.0 Å, a requirement that we call the backbone check (Methods). The three all-atom models lay between the model-free guess and the oracle, with median added-atom errors of 1.19–1.51 Å. RareFold lay beyond the guess (2.94 Å). To determine whether these errors originate from the modification itself, we compared them with two controls from the same proteins. The three all-atom models placed neighbouring canonical side chains with median errors of only 0.23–0.25 Å. When the residue was predicted without its modification, they also placed its parent atoms with median errors of 0.24–0.26 Å. The error of the added atoms therefore originates from the modification rather than from the surrounding structure or from the parent residue.

**Table 1.**
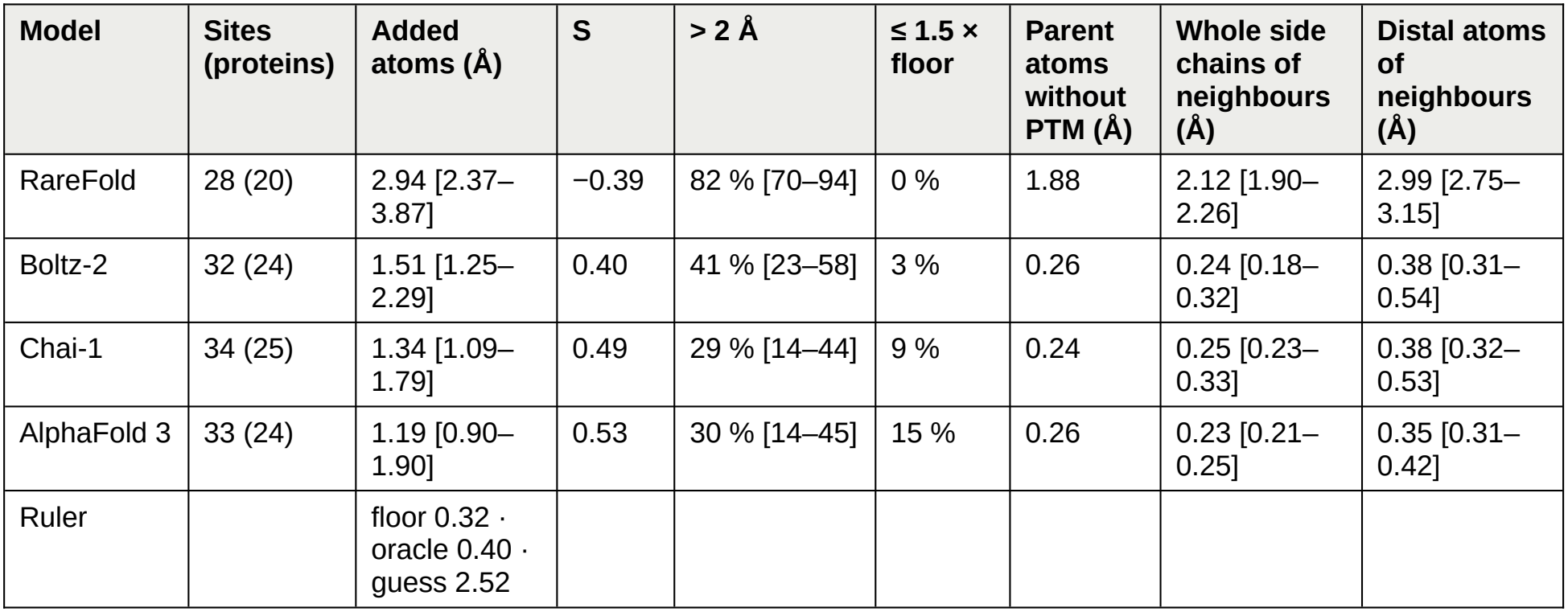
Oxidised Cys/Met, top-ranked of five samples (RareFold deterministic); sites whose local backbone is within 1 Å and whose added atoms are complete. Medians with 95 % confidence intervals from a UniProt-clustered bootstrap. S, skill score (0 = model-free guess, 1 = oracle). For each all-atom model the intervals for neighbouring side chains, whole or distal atoms only, and for added atoms do not overlap; the three all-atom models lie between guess and oracle, RareFold beyond the guess. > 2 Å: catastrophic placements; ≤ 1.5 × floor: placements within 1.5 times the experimental noise floor; neighbours: canonical side chains within ±8 residues, whole or distal atoms beyond Cγ. On the 32 sites common to the three all-atom models the medians are 1.51 (Boltz-2), 1.39 (Chai-1) and 1.30 Å (AlphaFold 3); on the 27 sites common to all four, 3.14, 1.57, 1.35 and 1.46 Å. Buried sites only (relative accessibility < 20 %): 2.65, 1.39, 1.43 and 1.43 Å, the all-atom models between guess and oracle.

A fair comparison must also account for the position of the atoms along the side chain, because the ends of side chains are the most difficult part to predict [30,31]. We therefore compared the added atoms with the distal atoms of the same neighbours, that is, the atoms beyond Cγ. Figure 3A shows that these distal atoms were placed with median errors of 0.35–0.38 Å. The added atoms exceeded them by a median of 0.81–1.22 Å per site, and the 95 % confidence intervals excluded zero for all three models (Table 1, Table S14). This PTM-specific gap is shared by three independently trained models, which also tend to fail at the same sites. Across the 32 sites common to all three models, their errors were correlated, with Spearman correlation coefficients (ρ) of 0.36–0.64. Five sites were catastrophic, that is, incorrect by more than 2 Å, in all three models.

**Figure 3.**
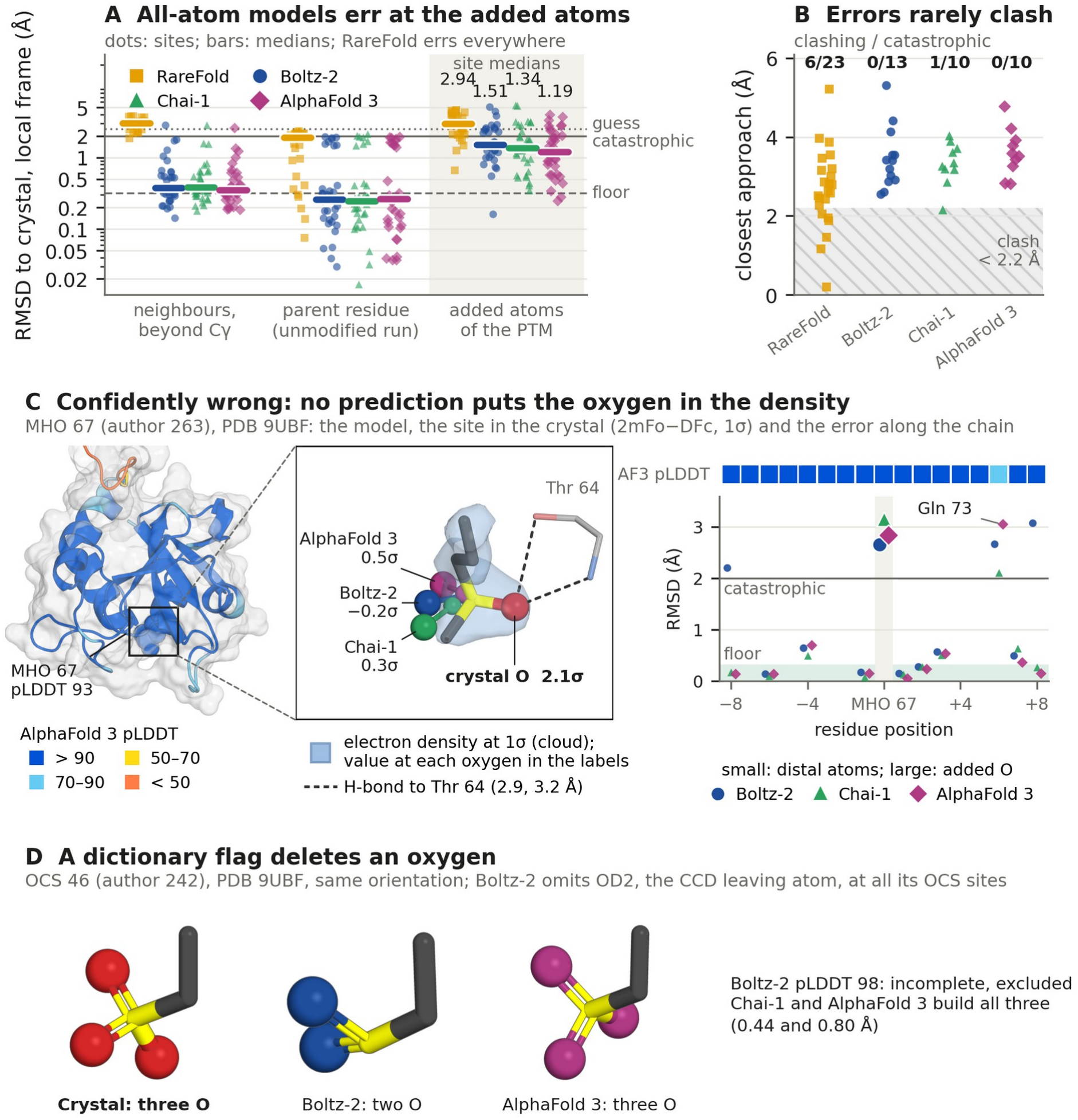
Where and how the models fail, oxidised Cys/Met. (A) RMSD per site (dots) and median (bars) for the distal atoms (beyond Cγ) of neighbouring canonical residues (±8 residues), the parent atoms of the modified residue in the unmodified prediction, and the added atoms; logarithmic axis. (B) Closest approach of the added atoms to any other residue in catastrophic placements, with the number clashing over all (all-atom models: 1 of 33); shaded, steric clash (< 2.2 Å). (C) MHO 67 (author residue 263), PDB 9UBF, one of the five oxidation sites where all three all-atom models are catastrophic. Left to right: the AlphaFold 3 model by pLDDT; the crystal side chain in its 2mFo−DFc density (translucent 1σ surface, drawn within 1.6 Å of it and of every predicted oxygen), hydrogen-bonded to Thr 64, with the S–O bond and oxygen of each model (its own sulfur as a small bead; that of Chai-1 sits 0.7 Å from the crystal sulfur); labels give the density at each oxygen (crystal 2.1σ, models −0.2 to 0.5σ); RMSD of the distal atoms (beyond Cγ) of residues within ±8 positions (small markers) and of the added oxygen (large). RareFold and the torsions of every model: Figure S1. (D) OCS 46 (author residue 242), PDB 9UBF, one orientation: Boltz-2 omits one oxygen (OD2), a leaving atom in the Chemical Component Dictionary; Chai-1 and AlphaFold 3 build all three. Incomplete sites are excluded from Table 1.

We next examined whether the incorrect added atoms are accompanied by an incorrectly positioned parent residue. In the modified prediction, the parent atoms had median errors of 0.29–0.32 Å at correctly placed sites. At catastrophic sites, the parent atoms were displaced by more than 1 Å in 6 of 13 Boltz-2, 9 of 10 Chai-1 and 5 of 10 AlphaFold 3 placements. In half or more of these cases in each model, the unmodified prediction had already displaced them, and declaring the modification rotated the sulfur (the χ1 torsion) at only one to three sites per model. At the remaining catastrophic sites, the parent atoms stayed within 1 Å, and only the added atoms were misplaced (Table S21).

RareFold fails in a qualitatively different way. It constructs every atom of the modification, but with distorted sulfur–oxygen bond geometry. At every sulfenic acid (CSO) site the bond length is 1.22 Å, whereas crystal structures give 1.6–1.8 Å. In the sulfinic and sulfonic acids (CSD and OCS) the bond length varies between 1.1 and 1.7 Å. At both methionine sulfoxide sites it is 2.8 Å, with the oxygen only 1.35 Å from Cε (Figure S1). RareFold also misplaces unmodified side chains, with a median error of 2.12 Å, consistent with the canonical side-chain errors reported by its developers [10]. A large part of its error on modified residues is therefore inherited from general side-chain packing (Table 1). Counting each protein once, all three all-atom models performed better than RareFold (p = 0.0004–0.007). The three all-atom models did not differ significantly from one another (p = 0.21–0.57).

These conclusions do not depend on the selection of sites. The ranking of the models persists on the sites common to all models and on buried sites alone (Table 1 note, Table S9). Neither crystal contacts (Table S5) nor familiarity with the protein explains the error. For 7–11 oxidation sites per model, neither the protein nor a protein with at least 90 % identity had a structure before the model’s training cut-off. At these sites, neighbouring side chains were placed as accurately as in familiar proteins (median 0.24–0.28 Å, against 0.20–0.24 Å). The added atoms were placed no worse (0.96–1.29 Å, against 1.35–1.65 Å; Table S22). Only one to three of these sites lack any homologue with at least 30 % sequence identity.

The all-atom errors are mostly clash-free selections of an incorrect rotamer. Among the catastrophic all-atom placements, the added atoms clashed with another residue only once, in Chai-1, and this clash was a borderline contact of 2.16 Å, just below the clash cut-off of 2.2 Å. RareFold clashed in 6 of its 23 catastrophic placements. The median closest approach of the added atoms to other residues was 3.3–3.6 Å for the all-atom models (Fig. 3B, Table S3).

The electron density supports the crystal model rather than the predictions. At 28 of the 33 catastrophic all-atom placements, the deposited added atoms lie in 2mFo−DFc density (median 1.9–2.1σ). Most predicted positions lie outside this density (median −0.3 to 0.2σ), and only 4 of the 28 exceed 1.0σ. No predicted position is supported by unexplained mFo−DFc density of 3σ or more. The remaining five placements are at three reference sites with weak density, and their exclusion changes no model median by more than 0.07 Å (Table S15).

Figure 3C shows one of the five oxidation sites where all three all-atom models are catastrophic. At methionine sulfoxide 67 of PDB 9UBF, all four models place the oxygen 2.5–3.2 Å from its deposited position, although the residue pLDDT is 90–98. The deposited oxygen lies in 2.1σ density, whereas the oxygens predicted by the all-atom models lie in 0.5σ or less. At this site, Boltz-2 and AlphaFold 3 generate the opposite sulfoxide diastereomer, which matches neither the crystal structure nor the CCD definition. AlphaFold 3 does so with every carbon in place (Cε 0.44 Å from the crystal) and positions the oxygen where the crystal sulfur carries its lone pair (Figure S1). Boltz-2 generates the opposite diastereomer at both methionine sulfoxide sites of the benchmark, and AlphaFold 3 at one (Table S19).

### 2.3 Confidence does not flag the error, and more seeds do not fix the top-ranked placement

We next examined whether the models’ confidence reveals these errors. A confidence estimate can fail in two ways. It can rank errors poorly, which is a failure of discrimination, or its absolute values can be incorrect, which is a failure of calibration. Within CSO, residue pLDDT showed only a weak correlation with the added-atom error in the three all-atom models (ρ = −0.35 to −0.43, p = 0.04–0.09, 24 sites each; RareFold ρ = −0.19). Confidence therefore discriminates errors only weakly, and its calibration was poor in every model. At pLDDT ≥ 90, the modified residue was catastrophic at 33 % of oxidation sites in Boltz-2, 25 % in Chai-1 and 23 % in AlphaFold 3. For the matched distal atoms of canonical residues in the same proteins, the corresponding frequencies were 14 % in Boltz-2, 7 % in Chai-1 and 8 % in AlphaFold 3 (Fig. 4A, B). With so few sites available, the excess is statistically clear only for Boltz-2, with a 2.3-fold difference (95 % CI 1.1–4.0; Table S14).

**Figure 4.**
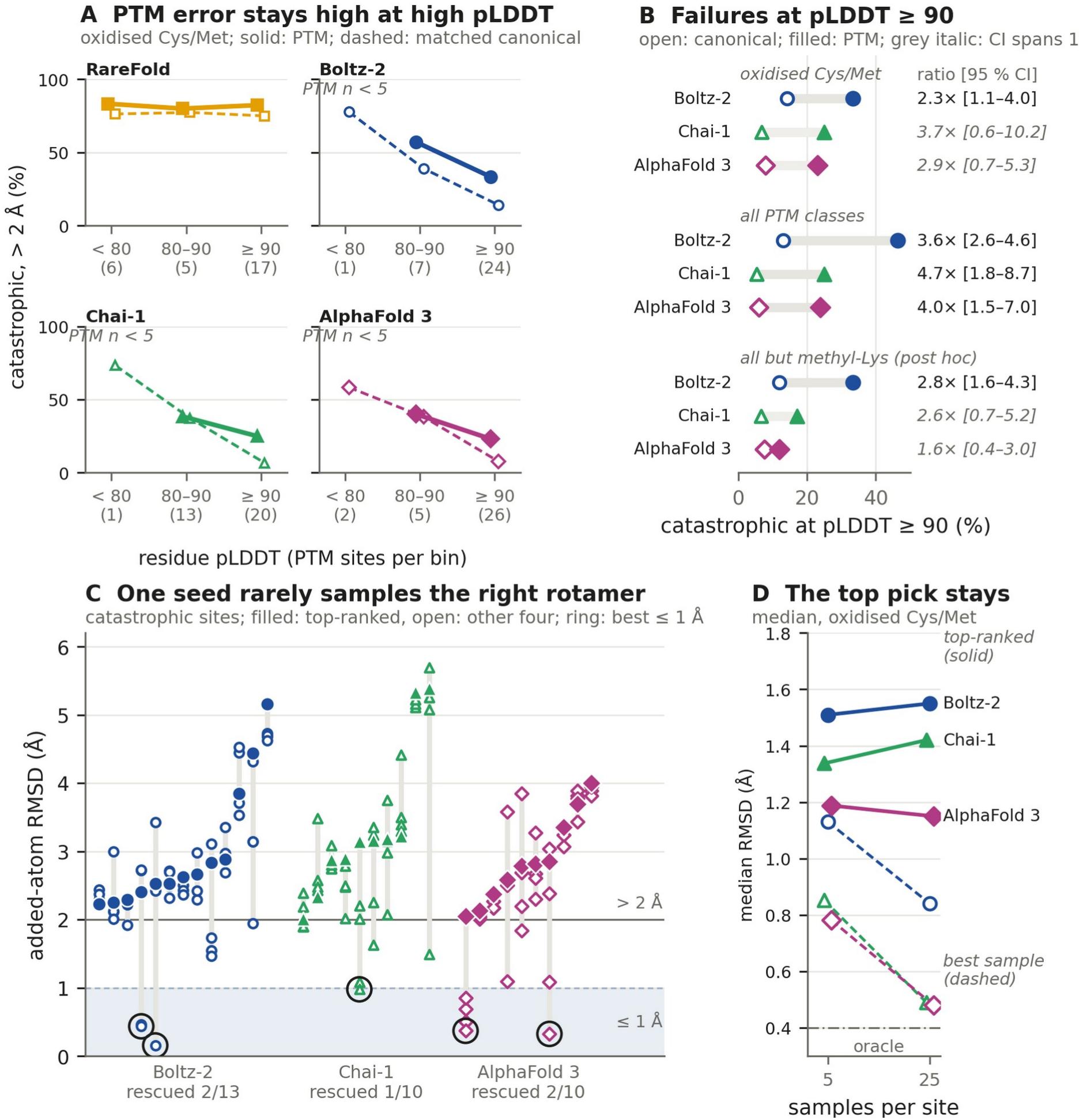
Confidence does not flag the error, and more samples do not fix the top-ranked placement. (A) Catastrophic fraction per residue-pLDDT bin, one panel per model, for the added atoms of the modified residue (solid) and for the distal atoms (beyond Cγ) of neighbouring canonical residues of the same proteins (dashed), oxidised Cys/Met; number of PTM sites per bin in parentheses; PTM bins with fewer than five sites are not drawn. (B) Catastrophic fraction at pLDDT ≥ 90, matched canonical atoms (open) versus PTM added atoms (filled), for oxidised Cys/Met, for all classes and, in an analysis added later, for all classes without methyl-lysine, with the PTM/canonical ratio and its 95 % UniProt-clustered confidence interval; ratios whose interval includes 1 in grey italics. RareFold is omitted because its canonical atoms are misplaced as well (Table S14). (C) All five diffusion samples at every oxidation site whose top-ranked sample is catastrophic: filled, top-ranked; open, the other four; ring, best sample within 1 Å. Best-of-five is a diagnostic, not a selection available to users. (D) Median added-atom RMSD over all oxidation sites, from the five samples of seed 42 to the 25 samples of five seeds, for the top-ranked sample (solid line, filled markers) and the best sample (dashed, open); dash-dot line, oracle (Table S17).

This result does not depend on the selection of canonical atoms. For canonical atoms at the depth of the added oxygens, namely the δ atoms of Asn, Asp, Ile and Leu, the frequency at pLDDT ≥ 90 was even lower, at 3–8 % (Table S23). For canonical atoms, the error frequency decreases steeply as confidence increases. For the modified residue, it decreases less and remains at 23–33 % at pLDDT ≥ 90. Declaring the modification barely changes confidence (median change in pLDDT 0.0–2.8, measured in predictions with one sample), and 90–100 % of the catastrophic all-atom placements carry pLDDT ≥ 70.

The residue average conceals part of the relevant information. AlphaFold 3 and Chai-1 report pLDDT for each atom, and their added atoms receive lower values than the residue as a whole (Table S16). No catastrophic AlphaFold 3 placement in any class reached an added-atom pLDDT of 90 (0 of 56), and only one Chai-1 placement did. However, only 30 of the 149 AlphaFold 3 placements reached this value at all, and most failures, 40 of 56 in AlphaFold 3, remained above 70. Over the full range, the added-atom pLDDT discriminated catastrophic placements only moderately. The area under the receiver operating characteristic curve (AUROC) was 0.77 for AlphaFold 3 and 0.72 for Chai-1. Both lower 95 % confidence bounds (0.65) fall below 0.70, the value that we required before recommending it as a filter (Table S16). Boltz-2 reports only one confidence value per residue.

If the correct rotamer were generated but ranked low, an improvement in ranking would solve the problem. To test this possibility, we examined all five samples that each all-atom model draws from one seed. At the catastrophic oxidation sites, a sample within 1.0 Å of the crystal structure existed in only 10–20 % of cases in each model (Fig. 4C, Table S11). By our criterion, set in advance, a fraction of at most 20 % indicates a sampling problem and a fraction of at least 50 % a ranking problem (Section 4.4). The observed fraction therefore indicates a sampling problem. In other words, within one seed the correct rotamer is rarely generated. Over all classes, the fractions were 7–13 %. Even the best of five samples, a selection that no user can make, leaves the median error at 0.78–1.13 Å and 18–25 % of sites catastrophic. The samples of one seed differ from each other by only 0.43–0.96 Å (median range) and seldom reach the experimentally observed rotamer.

Four further seeds changed this picture only in part (Fig. 4D, Table S17). Across 25 samples per site, a sample within 1.0 Å existed at 4 of 13 Boltz-2, 2 of 10 Chai-1 and 4 of 10 AlphaFold 3 catastrophic sites. Over all oxidation sites, the best of 25 samples approached the oracle (0.40 Å) in Chai-1 and AlphaFold 3, with median errors of 0.49 and 0.48 Å, but not in Boltz-2 (0.84 Å). Yet the models’ own ranking did not select these better samples. The top-ranked of the 25 samples had a median error of 1.15–1.55 Å and was catastrophic at 24–38 % of sites, no better than the top-ranked of five. For Chai-1, the sampling verdict therefore holds across seeds. For Boltz-2 and AlphaFold 3, the fraction over 25 samples falls between our two thresholds, and the difference between the best and the top-ranked sample shows that the ranking fails as well.

Taken together, these observations form a consistent picture. Within one seed, the models generate a narrow set of plausible but incorrect rotamers for the added atoms. Additional seeds widen this set, but the models’ confidence, which is dominated by an accurately predicted environment, does not distinguish the correct rotamer from the incorrect ones.

### 2.4 Generality across other PTM classes

To test whether the gap is specific to oxidation, we extended the evaluation of all four models to the remaining 136 hold-out sites (Table 2, Table S6). We considered the gap PTM-specific in a class only if, in all three all-atom models, the neighbours were positioned within 0.50 Å and the added atoms exceeded twice the class oracle, with a minimum of five proteins. By this criterion, the gap does not generalise across PTM chemistry as a whole, and we make no general claim. Outside oxidation, only methyl-lysine shows the gap in all three all-atom models. However, its 73 sites come from six proteins. Of these six, one meets our criterion for chemical methylation. Another one (UniProt Q25252, with 49 % of its lysines methylated, just below the 50 % threshold) contributes 44 of the sites. None of the six has evidence of biological methylation independent of the PDB (Table S12).

**Table 2.** All hold-out classes, top-ranked of five samples. Median added-atom RMSD in Å (catastrophic fraction, > 2 Å). Neighbouring canonical side chains are placed to 0.18–0.31 Å by the three all-atom models in every class, and their distal atoms to 0.28–0.52 Å; no verdict changes when the rule is applied to the distal atoms. ’PTM-specific gap’ follows the rule fixed in advance (neighbours ≤ 0.50 Å and added atoms > 2 × oracle in all three all-atom models). The rule counts each protein once; these UniProt-level medians differ from the site medians shown by at most 0.10 Å except for RareFold oxidation (2.65 Å), Boltz-2 methyl-lysine (2.76 Å) and Boltz-2 phospho (1.01 Å), and change no verdict (Table S6). Persulfide (2 sites) and acetyl-lysine (1 site) are listed in Table S6.

| **Class (codes, n sites)** | **Sites (proteins)** | **2 × oracle (Å)** | **RareFold** | **Boltz-2** | **Chai-1** | **AlphaFold 3** | **PTM-specific gap?** |
|---|---|---|---|---|---|---|---|
| Oxidation (CSO 25, CSD 6, OCS 2, MHO 2) | 28–34 (20–25) | 0.80 | 2.94 (82 %) | 1.51 (41 %) | 1.34 (29 %) | 1.19 (30 %) | yes |
| Methyl-lysine (MLY, MLZ, M3L) | 65–73 (6) | 1.73 | 4.34 (91 %) | 2.37 (58 %) | 2.17 (55 %) | 2.12 (55 %) | yes |
| Adduct (CME, YCM) | 11–12 (9–10) | 2.32 | 5.48 (100 %) | 2.31 (58 %) | 1.54 (42 %) | 1.73 (42 %) | no |
| Other (LLP 20, PCA 3) | 16–23 (16–23) | 1.08 | 12.45 (94 %) | 4.91 (87 %) | 1.09 (5 %) | 0.60 (0 %) | model-dependent |
| Phospho (SEP, TPO, PTR) | 3–7 (3–4) | 0.57 | 2.33 (67 %) | 1.27 (14 %) | 0.88 (14 %) | 0.68 (14 %) | not assessed (n < 10) |

The ’other’ class reveals a sharp difference between the all-atom models. It contains 20 pyridoxal-5′-phosphate-lysine (LLP) sites and 3 pyroglutamate sites. AlphaFold 3 places this class at the oracle, with a median error of 0.60 Å against an oracle of 0.54 Å and no catastrophic placement, and Chai-1 remains largely accurate (Table 2). Boltz-2 fails systematically (4.91 Å, 87 % catastrophic), with a median error of 5.21 Å on the 20 LLP sites alone. All 20 LLP sites are catastrophic, each with a steric clash (Table S3). In 19 of them, the cofactor’s own covalent bonds deviate by more than 0.3 Å from the crystal structure, and in 6 the C2 methyl group is detached. None of these distortions occurs in the other three models. In Boltz-2 itself, the surrounding canonical residues are still placed with a median error of 0.20 Å. Large, cofactor-like covalent modifications are thus handled unevenly across all-atom implementations, even when the pocket is predicted accurately. Phosphorylation and persulfides could not be evaluated, because fewer than ten sites passed the backbone check.

The confidence failure extends beyond oxidation, but unevenly. Over all classes, a placement of the modified residue at pLDDT ≥ 90 was catastrophic in 46 % of cases in Boltz-2, 25 % in Chai-1 and 24 % in AlphaFold 3. These frequencies are 3.6 to 4.7 times those for the matched distal atoms of canonical residues in the same proteins, with lower 95 % confidence bounds of 1.5–2.6 (Fig. 4B, Table S14). Methyl-lysine accounts for much of this difference, and unmodified lysine in the same proteins is misplaced as well. At pLDDT ≥ 90, the distal atoms of these lysines were catastrophic in 7–41 % of cases, depending on the model (Table S23).

Without methyl-lysine, the excess remains clear only for Boltz-2, with catastrophic placements at pLDDT ≥ 90 in 33 % of cases against 11.9 % for canonical atoms (2.8-fold, lower bound 1.6). For Chai-1 and AlphaFold 3, the frequencies were 17 % and 12 %, with lower bounds of 0.7 and 0.4. Counting each protein once lowers the AlphaFold 3 frequency from 12 % to 8 % (Table S23). Polar or flexible canonical side chains fail more often at pLDDT ≥ 90 than rigid ones (10–20 % against 2–6 % near oxidation sites). Nevertheless, their median error (0.46–0.57 Å) stays well below that of the added atoms.

### 2.5 Independent replication

To test whether the oxidation result depends on the 25 proteins of the primary set, we repeated the analysis on an independent set that was specified before any prediction (Methods). This set contains 30 cysteine sulfenic and sulfinic acid sites (CSO and CSD) from 23 proteins released in 2024–2025. Of these, 23 sites from 19 proteins passed the backbone check in each all-atom model (Table S24). The PTM-specific excess replicated in all three models. The added atoms were placed worse than the matched distal atoms of canonical neighbours by +1.25 Å in Boltz-2, +0.82 Å in Chai-1 and +0.51 Å in AlphaFold 3, and all 95 % confidence intervals lay above zero. The neighbouring side chains again had median errors of 0.21–0.25 Å, and their distal atoms 0.41–0.43 Å (Table 3, Fig. 1C).

**Table 3.** Independent replication (oxidised Cys/Met: CSO and CSD), top-ranked of five samples; sites passing the backbone check. Added atoms: UniProt-level median; 2 × oracle = 1.19 Å for this set. d: added-atom RMSD minus the median RMSD of the matched distal (δ and beyond) atoms of canonical neighbours, site median with UniProt-clustered 95 % CI. Verdict by the rule fixed in advance: (i) met in all three models, (ii) not met by AlphaFold 3, hence partial. Full results, sensitivity analyses and secondary strata in Tables S24–S27.

| **Model** | **Sites (proteins)** | **Added atoms (Å)** | **Neighbours, whole side chain (Å)** | **d (Å) [95 % CI]** | **> 2 Å [95 % CI]** |
|---|---|---|---|---|---|
| Boltz-2 | 23 (19) | 1.45 > 1.19 | 0.25 | +1.25 [+0.68, +1.37] | 26 % [11–43] |
| Chai-1 | 23 (19) | 1.41 > 1.19 | 0.21 | +0.82 [+0.35, +1.46] | 22 % [5–44] |
| AlphaFold 3 | 23 (19) | 1.00 ≤ 1.19 | 0.22 | +0.51 [+0.25, +1.10] | 17 % [5–30] |

The size of the error replicated for Boltz-2 and Chai-1 but not for AlphaFold 3, whose error fell below twice the oracle of this set. According to our replication rule (Section 4.6), the replication is therefore partial. Catastrophic placements were less frequent than in the primary set, at 17–26 % (Table 3), because more of the replication sites are sulfinic acids (13 of 23, against 6 of 32–34). The two oxygens of a sulfinic acid are chemically equivalent. With its sulfur within 1 Å of the crystal structure, no CSD placement in either set exceeded 2 Å (at most 1.94 Å over 48 placements). On CSO sites alone, catastrophic placements occurred at 40 % in Boltz-2, 40 % in Chai-1 and 30 % in AlphaFold 3, close to the 42 %, 29 % and 33 % of the primary set.

The replication ruler also sets a higher bar than the primary one. Its oracle is 0.60 Å instead of 0.40 Å, so the size criterion requires more than 1.19 Å. Half of its sites are sulfinic acids, and a third of these are in a rotamer that is rare in the library built from structures released before 2024. This library contains the 120 best-resolved conformations of each code without clustering. We report the ruler that was specified in advance. The sensitivity analyses gave the same picture, with partial replication among the sites common to all three models, at buried sites and for CSD alone (Table S25).

We also examined whether the replication proteins are independent of the primary proteins. The planned comparison left too few proteins for a verdict, because its identity measure (identical positions over the shorter chain) is inflated against a 38-residue peptide and a 1189-residue chain of the primary set. Measured as identical positions over aligned columns, only three replication proteins are at least 40 % identical to a primary protein. Without them, 16–17 proteins remain, and all three models meet both criteria (Table S25). As in the primary set, the failures showed no dependence on crystal contacts, and most catastrophic placements were at contact-free sites. Among 15 catastrophic placements, the electron density supported the deposited rotamer at 11 and the predicted one at none (Table S27).

The replication set also contains pyridoxal-lysine and cysteine sulfonic acid (OCS) sites, analysed separately, and these behaved as in the primary set. For pyridoxal-lysine, Boltz-2 again failed at every site, with a median error of 4.85 Å and distorted cofactor bonds at 21 of 22 verified sites. Chai-1 and AlphaFold 3 remained accurate, with median errors of 1.11 and 0.67 Å. For OCS, the errors of Chai-1 and AlphaFold 3 were small, 0.61 and 0.72 Å. This is expected, because the three chemically equivalent oxygens of OCS limit the error of a wrong rotamer unless χ1 is wrong.

Pooling the two sets increases the statistical power of the confidence comparison. We combined all primary oxidation sites with the CSO and CSD sites of the replication. In this pooled set, placements at pLDDT ≥ 90 were catastrophic 2.3 times as often as the matched canonical atoms in Boltz-2, 3.6 times in Chai-1 and 2.5 times in AlphaFold 3, with lower 95 % bounds of 1.32, 1.18 and 1.11. On CSO and CSD alone in both sets, however, the bounds for Chai-1 and AlphaFold 3 fall just below one (0.81 and 0.97; Table S26). The confidence failure is therefore clear for Boltz-2 in the primary set and in every pooled comparison, and it is supported, but not conclusive, for Chai-1 and AlphaFold 3.

### 2.6 Two reproducibility pitfalls in public tools

We also identified two pitfalls in public tools that affect anyone who models modified residues. First, RareFold’s published script predict_sc.py indexes the protein sequence with the loop variable of the modified-residue list. As a result, it inserts non-canonical residues at an incorrect position (10 of 10 pilot sites). All our results use the corrected line, pinned with both code hashes. Second, the wwPDB Chemical Component Dictionary flags one oxygen (OD2) of cysteine sulfonic acid (OCS) as a leaving atom. Boltz-2 follows this flag and omits OD2 at both primary sites and at all eight replication sites that it predicted, whereas Chai-1 and AlphaFold 3 include it (Fig. 3D). We excluded such incomplete residues from the main analysis. Users who model OCS with Boltz-2 should expect a sulfinate rather than a sulfonate.

## 3. Discussion

Our results show that three independently trained all-atom predictors reproduce the canonical environment of an oxidised cysteine or methionine almost exactly. However, they position the added atoms in an incorrect rotamer at approximately one third of sites, without steric warning and without a reduction in residue confidence. An independent set of proteins, specified before any prediction, reproduced this PTM-specific excess in all three models, although AlphaFold 3 erred less in that set (Section 2.5). A high residue pLDDT at a modified residue is therefore not evidence of a correct placement of the modification. Instead, it mainly reflects the accuracy of the surrounding structure. Residue pLDDT estimates the local distance agreement of the residue as a whole, to which one to three added atoms make only a small contribution. Per-atom pLDDT is the closer quantity, and it gave the best estimates of local accuracy in CASP16 [36].

The control analyses make this conclusion possible. Without the canonical control, RareFold’s error would appear PTM-specific, although it reflects general side-chain packing. Without the restriction of the control to distal atoms, the all-atom error could be dismissed as the known difficulty of predicting the ends of side chains [30,31]. Without the electron density, it could be attributed to errors in the deposited crystallographic model.

The sampling analysis indicates where improvement should come from. In ligand cofolding, Škrinjar et al. found that additional seeds produce better poses that the ranking fails to select, and that the sampling of the correct pose remains the main bottleneck [13]. Modified residues exhibit both effects. Within one seed, the correct rotamer is rarely generated. Five seeds generate it more frequently and, for Chai-1 and AlphaFold 3, bring the best sample close to the oracle. Yet the models’ own scores do not select it, so the top-ranked placement does not improve. Improvements in both sampling and ranking are therefore needed. Inference-time steering, as used here, does not close the gap. Boltz-2 ran with its potentials [4], which target clashes and stereochemistry, yet its oxidation misplacements are clash-free and incorrect, and its pyridoxal-lysine placements contain clashes (Section 2.4). Whether the potentials improve or worsen the placement was not tested, because Boltz-2 was not run without them.

These results suggest three natural targets for developers: training with modified residues as first-class chemistry, rotamer-aware sampling of the added atoms, and confidence estimates reported separately for the added atoms. Developers could also report the accuracy of modified residues for the added atoms alone, in combination with a canonical control.

For users, our results lead to five practical points. First, the side chain of a modified residue in a predicted model should be treated as one hypothesis among the library rotamers, however high its residue pLDDT, and compared with experimental density where available. Second, where a model reports pLDDT for each atom, the added atoms deserve a separate inspection. In AlphaFold 3, their pLDDT is lower than that of the residue and never reached 90 at a catastrophic placement. However, it separates errors only moderately and is not a sufficient filter on its own. Third, additional seeds improve the best sample but not the top-ranked one, so additional sampling is useful mainly when the correct sample can be identified by independent information, such as experimental density. Fourth, the configuration of a methionine sulfoxide requires verification, because Boltz-2 and AlphaFold 3 built the opposite diastereomer at some sites (Table S19), and the two diastereomers are reduced by different enzymes [2]. Fifth, two tool-specific pitfalls require attention. Boltz-2 omits OD2 of cysteine sulfonic acid, and RareFold’s published script places modified residues at an incorrect position unless it is corrected (Section 2.6).

These results sit alongside a report that AlphaFold 3 positions modified residues correctly in chromatin reader domains [23]. Reader pockets such as aromatic cages are well represented among the structures available for training, and they hold the modified side chain tightly. By design, our hold-out excludes earlier structures of the same modification at the same site and evaluates the added atoms alone. Familiar recognition sites can therefore be reproduced, whereas added atoms at sites new to the model are not. Similarly, the 70 % of AlphaFold 3 oxidation placements within 2 Å in this study is not directly comparable with the 51 % reported by its developers for modified residues [3], because their figure combines modification types in low-homology chains and uses pocket RMSD.

Three analyses that we planned in advance ended without a verdict (Table S10). The memorisation control compared, in Boltz-2, sites whose modification had already been deposited before the training cut-off with the hold-out. It reached 17 analysable seen sites, below the minimum of 20 that we had set. These seen sites were predicted more accurately than the hold-out sites (1.02 against 1.98 Å, p = 0.08), consistent with the dependence on training similarity reported for cofolding models [13,16]. Across the hold-out, however, the gap is no smaller where the protein itself is new (Table S22). The AUROC intervals were too wide for a verdict, because their upper bounds reached 0.70 or more (Table S7). In addition, the association between pLDDT and error weakens from global to local evaluation (for RareFold over all codes, ρ from −0.47 to −0.16; Table S4), which is relevant when our results are compared with RareFold’s published calibration [10].

The ruler is independent of any model. Its floor, oracle, crystal-form-matched floor and hold-out definition can be applied without modification to future models, an important property because the models themselves are updated every few months. Its library contains the best-resolved conformations of each code without clustering, so its oracle depends on the composition of protein families before the cut-off (Section 2.5). Future rulers would benefit from libraries clustered by protein or rotamer [28]. We report RareFold as an evolving model, and our results refer to the pinned version.

### Limitations

Our study has several limitations. The census is small because the PDB contains few suitable structures. Only 25 proteins with oxidised Cys/Met pass the filters after the training cut-offs. The replication adds 23 proteins (19 after the backbone check), with partial agreement. The methyl-lysine result is based on six proteins. Phosphorylation could not be evaluated, because most hold-out phosphosites are short peptides bound in complexes that do not fold as monomers. We report confidence intervals for every main estimate, and the differences between the all-atom models are not significant.

Three methodological choices may affect the absolute values. First, AlphaFold 3 received the shared ColabFold alignment without its own data pipeline or templates, so that every model received identical inputs. Its native data pipeline could position some side chains differently. Second, the main results use the top-ranked of five samples from one seed. With five seeds, the best sample improves but the top-ranked one does not (Table S17), so the main results do not depend on the number of seeds. Third, all predictions are monomeric. A ligand, metal or other chain lies within 5 Å of 9 of the oxidation sites, and only crystal lattice contacts lie near 3 more. Catastrophic placements are more frequent at the former (56 % in each all-atom model). At contact-free sites, however, the added atoms are still positioned with median errors of 1.12–1.34 Å, with 18–30 % catastrophic (Table S5). The cofolding models were not rerun in the presence of these partners.

We did not run a conventional side-chain packer with rotamers for modified residues. However, the oracle and the model-free guess define the range of performance that a method selecting from the library could achieve. Finally, part of the crystallographic cysteine oxidation may be induced by radiation or light [37,38]. None of the 25 oxidation proteins has UniProt evidence for the oxidation that is independent of the PDB (Table S18). The benchmark therefore measures the placement of atoms that are present in the crystal, and its biological interpretation is limited accordingly. We examined the residue-level reliability of the crystal structures [39] by restricting the analysis to fully occupied residues with B-factors below twice the structure median, a restriction that changes no verdict (Table S13). The electron density supports 31 of the 34 reference positions (Table S15).

## 4. Methods

### 4.1 A census of hold-out sites

We collected PTM residues from the PDBe API (22 655 entries, 212 022 modified residues). Hold-out sites originate from X-ray crystal structures at ≤ 2.0 Å resolution released on or after 2025-07-01, after the training cut-offs of all four models (2021-01-12 to 2023-06-01; Table S1). For each combination of UniProt site and modification code, we retained the representative structure with the best resolution, which yielded 202 sites. Sites are named by PDB entry, chain and the residue’s position in the deposited sequence (mmCIF label_seq_id). This position can differ from the author numbering shown by most molecular visualisation programs. For example, MHO 67, OCS 46, Thr 64 and Gln 73 of 9UBF (Fig. 3) correspond to author residues 263, 242, 260 and 269.

A release-date cut-off alone does not exclude the protein itself. For 53–57 % of the 173 final sites, the same protein has a structure released before the model’s training cut-off, and for 91–94 % a homologue of at least 30 % sequence identity has one (Table S22). We therefore define leakage at the level of the modification at the site. A site shows tier-3 leakage if the same modification occurs at the same UniProt position in an entry released before the cut-off, and we selected only representatives without tier-3 leakage.

We verified that each input carries the expected modification at the target position. Of all inputs, 26 failed this verification. Of these, 12 contained residues outside RareFold’s alphabet, and 14 had numbering or entity mismatches. This verification yielded 176 sites. Three of these were later found to carry the same modification at the same position before the cut-off and were excluded (Section 4.5), which left 173. We applied no filter on occupancy, B-factor or chain length (chains up to 1189 residues; Section 4.5 gives a sensitivity analysis). Where the modified residue has alternate conformers, conformer A is the reference. Evaluation of these oxidation sites (eight or nine per model) against the closest modified conformer instead rescues one or two catastrophic placements in each all-atom model and none in RareFold (Table S20). The benchmark is thus not a sample selected by us but the complete set of PDB sites that pass these filters. For oxidised Cys/Met it comprises 35 sites in 25 proteins, of which 28–34 pass the backbone check for each model. Two further sites carry the modification only as alternate conformer B and were excluded at the analysis stage.

### 4.2 The model-free ruler

The experimental noise floor is the side-chain RMSD between two independent crystal structures of the same UniProt site [34,40]. We computed it in the local frame of the residue (N, Cα and C atoms), without hydrogens and with symmetry correction for equivalent atoms. It is reported separately for parent atoms, those of the unmodified amino acid, and for added atoms. As a backbone control, we superimposed the two structures on the N, Cα and C atoms of a ±5-residue window (2 130 pairs, 1 030 sites, 26 codes; backbone control 0.11 Å). Pairs whose backbone windows differ by more than 0.5 Å were excluded, which left 1 863 pairs with added atoms for the floor. Pairs were classified as belonging to the same crystal form (same space group, cell edges within 1 % and angles within 1°) or a different one.

The oracle and the model-free guess are derived from a rotamer library for each code. We constructed this library exclusively from structures released before the hold-out cut-off (1 July 2025). It contains up to 120 conformations per code at the best resolution, as deposited and without clustering. It excludes the target entry, its partners and other entries of the same site. Library members were superimposed on the target’s own backbone frame. The oracle is the library member closest to the answer. The model-free guess is the modal rotamer, defined as the medoid of the largest χ1 bin.

To place a prediction on the ruler, we used the skill score S = (guess − model)/(guess − oracle), which is 0 for the model-free guess and 1 for the oracle. S is computed for each site with the oracle and guess of that site’s code and summarised as the median over sites. It is reported only where the guess lies further from the oracle than the noise floor of the code, a condition that holds for every oxidation code. Floor, oracle and guess values quoted for a class are medians of per-code values over the class’s hold-out sites. The floor is derived from the experimental pairs, and the oracle and guess are derived from the library evaluated at the hold-out sites themselves. All side-chain RMSD values of predictions are computed in the same local residue frame, and the ±5-residue window is used only for the backbone check.

Symmetry-equivalent atoms are permuted for the oxygens of sulfinate, sulfonate, phosphate (including that of pyridoxal-lysine), carbamate and γ-carboxyglutamate groups, for the methyl groups of di- and trimethyl-lysine and for the terminal pairs of Asp, Glu, Arg, Val and Leu. Aromatic rings may flip. For pyroglutamate, the single added atom is the ring oxygen, whose atom name (OE) differs from that of the glutamine oxygen (OE1).

### 4.3 Predictions

All models were run at their latest official release: RareFold commit 9b43dca9 with a one-line correction to predict_sc.py (Section 2.6), Boltz 2.2.1 with its inference-time potentials (--use_potentials), chai_lab 0.6.1 and AlphaFold 3 v3.0.5. No model received structural templates. Every model received the identical ColabFold MMseqs2 alignment [41] for every chain, with the query row set to the canonical sequence, and chains were predicted as monomers. Each site was predicted with the modification explicitly declared. For the parent-atom control, it was predicted again with the parent residue in its place and all other modifications unchanged. RareFold and Boltz-2 ran this control at every site, and Chai-1 and AlphaFold 3 at the oxidation sites.

Boltz-2, Chai-1 and AlphaFold 3 drew five diffusion samples from one seed (42), and we analysed each model’s own top-ranked sample (Boltz-2 rank 0, Chai-1 highest aggregate score, AlphaFold 3 highest ranking score). Selecting a sample by its accuracy was not allowed, except in the diagnostic of Section 2.3. For that diagnostic, oxidation sites were also predicted with four further seeds (1–4), which gave 25 samples per site. RareFold is deterministic and therefore produces a single prediction. Unmodified predictions used a single sample.

Two technical adjustments left the models, their weights and their settings unchanged. First, AlphaFold 3 maps pyroglutamate (PCA) to its CCD parent glutamate, whereas PDB and UniProt sequences carry glutamine. For pyroglutamate sites, the query row of the alignment was therefore set to E at that position only, so that AlphaFold 3’s own query check passes. Second, GPU memory limits the maximum chain length per card. RareFold exceeded 12 GB at 467 residues, and the one 1189-residue chain exceeds 24 GB in Chai-1 (fixed 1536-token bucket). That chain, and eight further sites run on 12 GB cards, used a memory allocator that places only overflowing tensors in host memory.

### 4.4 Metrics and statistics

Side chains are evaluated only where the local backbone (±5 residues) of the prediction being scored is within 1.0 Å of experiment, a requirement that we call the backbone check, and only for codes whose added atoms are all built. Sites that fail this check form separate strata. A placement is catastrophic when the added-atom RMSD exceeds 2 Å. The canonical control is the median side-chain RMSD of residues within ±8 positions of the target in the same modified prediction, measured with the same procedure. Because the added atoms are located at the distal end of the side chain, where canonical errors are also largest [30,31], we repeated the control on matched distal atoms. These are the heavy atoms beyond Cγ of neighbouring Arg, Asn, Asp, Gln, Glu, His, Ile, Leu, Lys, Met, Phe, Trp and Tyr.

At oxidation sites, we compared the reference with PDBe 2mFo−DFc and mFo−DFc maps (σ, the root-mean-square value of the map over the unit cell). Map values were interpolated at the deposited added atoms and at the predicted ones after superposition of the ±5-residue backbone window. A reference counts as supported at ≥ 1.0σ with no mFo−DFc below −3.0σ. A prediction counts as supported when mFo−DFc reaches +3.0σ at a predicted atom. The physical-validity check reports the minimum distance from the added atoms to any heavy atom of another residue, and distances below 2.2 Å count as clashes [14].

We analysed confidence separately for discrimination and calibration. Discrimination is measured by the Spearman ρ between residue pLDDT and error within a single code and by the AUROC for catastrophic errors. Calibration is measured by the error frequency per pLDDT bin, in comparison with the matched canonical atoms of the same proteins. Where a model reports pLDDT for each atom (AlphaFold 3, Chai-1), we also analysed the mean over the added atoms. To separate sampling from ranking, we determined at each catastrophic top-ranked site whether any of the five samples lies within 1.0 Å. At oxidation sites, we determined the same for the 25 samples from five seeds. A fraction of at least 50 % indicates a ranking problem, and a fraction of at most 20 % a sampling problem. Medians carry 95 % confidence intervals from a bootstrap that resamples UniProt entries (10 000 resamples; 2 000 for ratios and AUROC). Paired comparisons use Wilcoxon signed-rank tests with each UniProt entry counted once.

### 4.5 Analysis plan, deviations and later additions

Every threshold was written into a dated, version-controlled analysis plan before the corresponding number existed. The rules, their dates and outcomes are listed in Table S10, and rules whose conditions were not met are reported without a verdict. These thresholds include the sampling and ranking criteria (Section 4.4), a lower 95 % confidence bound of the AUROC of at least 0.70 before added-atom pLDDT is recommended as a filter, the minimum of 20 sites for the memorisation control, the criterion for a PTM-specific gap (Section 2.4) and the replication rule (Section 4.6). The thresholds also include a 1.5-fold threshold for an effect of crystal form on the noise floor, which oxidised Cys/Met does not reach (0.28 against 0.36 Å).

Analyses added after the first results are identified as such in the Supporting Information (Tables S3, S5, S12, S20–S23 and S25). In the main text, these are the leakage and novelty of proteins and homologues (Sections 2.2 and 4.1), the evaluation of alternate conformers (Section 4.1), the parent atoms at catastrophic sites, the correlation of errors across models and the five sites catastrophic in all three models (Section 2.2), the breakdown of crystal contacts by partner type (Limitations), the breakdown of UniProt Q25252 and the check for PDB-derived evidence among the six methyl-lysine proteins and the comparison of polar and rigid canonical side chains (Section 2.4), the comparison with canonical δ atoms, the lysine analyses and the analyses without methyl-lysine (Sections 2.3 and 2.4), the bond geometry of pyridoxal-lysine in Boltz-2 (Section 2.4), and the share of sulfinic acids in the replication and the identity measured over aligned columns (Section 2.5).

Deviations from the plan are described in full in the Supporting Information. A rule for atom completeness, specified in advance, was applied late to two Boltz-2 sites. Its application triggered the switch from one to five diffusion samples that had also been specified in advance (median change −0.47 Å against a threshold of 0.30 Å), so all three diffusion models were run with five samples (one-sample results in Table S8). Three planned site filters (occupancy, B-factor and chain length) were not implemented, and the restriction of the oxidation set to sites that meet them leaves every verdict unchanged (Table S13). Analyses added after an internal review of the draft were specified with their criteria before being computed (Tables S14–S19).

Errors found in reviews of the earlier bioRxiv version and of the final draft, and three code errors found during the preparation of the replication (Section 4.6), were corrected throughout before submission. One of these code errors had admitted the three sites that are now excluded (Section 4.1). Each correction is described with its effect in the Supporting Information. The largest, a rotamer library that omitted entries whose author and label chains differ, had misidentified the modal CSO rotamer. As a consequence, the model-free guess for oxidised Cys/Met is 2.52 Å, not 4.37 Å as in the bioRxiv version, so the skill scores are lower and RareFold lies beyond the guess. No verdict changed except the descriptive adduct entry of Table 2, where no model now exceeds twice the class oracle (Boltz-2 2.31 against 2.32 Å).

### 4.6 Independent replication set

After the primary results, a second census was specified and committed before any prediction (replication rules in Table S10). Two independent external reviews of the design preceded the runs. An external examination of the setup, without access to the results, followed them. The result tables were opened while that examination was still under way and before a reporting rule had been formally agreed, and its corrections were applied regardless of their direction (Supporting Information).

Sites originate from X-ray crystal structures at ≤ 2.0 Å released between 2024-01-02 and 2025-06-30. This period lies after the training data of all three all-atom models and after the validation set of Boltz-2, which extends to 2024-01-01. The census rules of Section 4.1 apply, with tier-3 leakage defined relative to 2024-01-02, chains matched by their author chain name and every primary site excluded. RareFold was not run, because its validation set contains PDB entries released after its training cut-off. Of 63 verified inputs, two whose modification is present only in an alternate conformer were removed before the runs, which left 61. These are 30 CSO and CSD sites from 23 proteins (the primary stratum), 9 OCS sites and 22 LLP sites (secondary strata). The three oxygens of OCS are equivalent, so an incorrect rotamer cannot move them by much more than 1.4 Å unless χ1 is incorrect, and Boltz-2 omits OD2.

Boltz-2, Chai-1 and AlphaFold 3 were run exactly as described in Section 4.3. Boltz-2 and AlphaFold 3 ran on one graphics card (RTX 4090) and Chai-1 on another (RTX 3090). The longest chain, an OCS site of 1235 residues, required a host-overflow allocator in Chai-1 and exceeded the memory available to Boltz-2. The ruler was reconstructed from structures released before 2024-01-02.

The verdict, specified in advance, required two conditions in each model: (i) an excess of the added-atom error over the matched distal atoms of canonical neighbours, with a UniProt-clustered 95 % confidence interval above zero, and (ii) neighbouring side chains within 0.50 Å and a UniProt-level added-atom median above twice the set’s oracle. Both conditions in all three models meant replicated. Condition (i) in all three models with (ii) failing in at least one meant partial replication. Condition (i) failing in any model meant no replication, and fewer than ten proteins meant an inconclusive result. Rerunning three primary sites showed that Boltz-2 and AlphaFold 3 reproduce bit for bit on the same GPU model but differ by up to 0.84 Å at single sites across GPU models. Chai-1 0.6.1 is not deterministic even on the same GPU (up to 0.39 Å). Individual site values therefore carry this variability, whereas medians are robust to it.

## Author Contributions

S.Q.: conceptualisation, methodology, software, investigation, formal analysis, visualisation, writing – original draft. J.R.: supervision, conceptualisation, writing – review and editing.

## Acknowledgments

The authors thank the Centre for Advanced Technologies (Universitet 7, 100174 Tashkent, Uzbekistan) for providing computational resources.

## Data Availability Statement

The data that support the findings of this study are openly available at Zenodo (https://doi.org/10.5281/zenodo.24490114, all versions; version 2 accompanies this article): inputs, alignments, predictions of all four models (including all five samples and, for Boltz-2, Chai-1 and AlphaFold 3, four additional seeds), the replication set (inputs, alignments and five-sample predictions of the three all-atom models), per-site result tables, analysis scripts and the dated decision-rule log. The analysis code is also available at https://github.com/Kushimboev/rarefold-ptm-benchmark. AlphaFold 3 outputs are provided subject to the AlphaFold 3 Output Terms of Use and are excluded from the CC BY licence of the rest of the package; model parameters are not redistributed.

## Supporting Information

Additional supporting information can be found online in the Supporting Information section: Tables S1–S27, Figure S1 and a description of deviations from the pre-specified analysis plan.

