## Supporting Information for "Confident but misplaced: a model-free ruler for post-translational modification placement by AI structure predictors"


All tables are generated by scripts/p21_supplement_tables.py (Table S13: scripts/p26_filter_sensitivity.py; Tables S14–S19: scripts/p27–p32; Tables S20–S23 and S5 (continued): scripts/p40–p45, post hoc after external reviews) from the per-site result files deposited with the data package; no number in this document was entered by hand. Oxidised Cys/Met = CSO, CSD, OCS, MHO. Unless stated otherwise, rows refer to sites whose predicted ±5-residue backbone is within 1.0 Å of experiment (R18) and whose modification atoms are complete (R17). Main results use five diffusion samples for Boltz-2, Chai-1 and AlphaFold 3, with each model's own top-ranked sample (R29); RareFold is deterministic. Tables S24–S27 (scripts/p46–p49) report the independent replication set (rules R44–R44b; main text Sections 4.6 and 2.5). In this version three code errors were corrected and every table regenerated (main text Section 4.5): census chains matched to SIFTS by author identifier, solvent accessibility mapped explicitly from the label to the author residue number (it had looked up the label number among author numbers), and rotamer-library entries looked up by author chain.

#### Contents



| | |
|---|---|
| **Table S1** Model versions, training-data cut-offs and inference settings | 2 |
| **Table S2** Added-atom noise floor between independent crystal structures of the same site, split by crystal form (R25) | 2 |
| **Table S3** Physical-validity audit of catastrophic placements (added-atom RMSD > 2 Å) by chemical class (R28): closest … | 3 |
| **Table S4** Association between residue pLDDT and added-atom error under three evaluation protocols (R23; one-sample … | 4 |
| **Table S5** Crystal environment of oxidised Cys/Met sites (R24): heavy atoms of symmetry mates (lattice), ligands, metals … | 4 |
| **Table S6** All four models on every chemical class of the 173-site hold-out (R30; top-ranked of five samples for Boltz-2, … | 5 |
| **Table S7** Discrimination of catastrophic errors by residue pLDDT (R26): AUROC with 95 % confidence intervals from a … | 6 |
| **Table S8** Sensitivity to the number of diffusion samples (R20, R29): added-atom RMSD of oxidised Cys/Met for one sample … | 6 |
| **Table S9** Pre-specified strata (R10, R7): buried (relative solvent accessibility < 20 %) versus exposed sites, and chain … | 7 |
| **Table S10** Decision rules, each written into the dated project plan before the corresponding measurement (git history), … | 7 |
| **Table S11** Sampling versus ranking (R31) | 11 |
| **Table S12** Origin of methylation for the methyl-lysine class (R32), from deposited metadata only, summarised | 12 |
| **Table S13** Sensitivity of the main oxidised Cys/Met results to the three site filters listed in the plan but not … | 13 |
| **Table S14** Matched distal control (R34) | 13 |
| **Table S15** Electron density at oxidised Cys/Met sites (R35) | 14 |
| **Table S16** Atom-level confidence of the added atoms (R36) | 14 |
| **Table S17** Additional seeds at oxidised Cys/Met sites (R37): four further seeds with five diffusion samples each (25 … | 15 |
| **Table S18** UniProt annotation of the oxidised Cys/Met sites (R38), summarised | 15 |
| **Table S19** Sulfur configuration of methionine sulfoxide (R39) | 15 |
| **Table S20** Post hoc (R41): oxidation sites whose modified residue has alternate conformers, scored against conformer A … | 16 |
| **Table S21** Post hoc (R42): side-chain atoms of the unmodified amino acid (parent atoms) in the modified prediction at … | 16 |
| **Table S22** Post hoc (R40): results by protein novelty against each model's own training cut-off | 16 |
| **Table S23** Post hoc (R42): catastrophic fraction at residue pLDDT ≥ 90 by class, without methyl-lysine and counting each … | 18 |
| **Table S24** Independent replication set (R44–R44b): every census site (code_PDB_chain_residue, chain by author identifier) … | 20 |
| **Table S25** Replication verdict by the pre-set rule (R44b) for the primary CSO+CSD stratum, its pre-specified sensitivity … | 23 |

**Table S26** Primary, replication and pooled sets, reported beside and never instead of the separate results: catastrophic … 25
**Table S27** Replication set, descriptive controls on CSO+CSD sites: protein novelty against each model's training cut-off, … 26
**Figure S1** Newman projections of the two sites of main-text Figure 3 27
**Deviations** (pre-specified analysis plan) 28


**Table S1.** Model versions, training-data cut-offs and inference settings. The replication set (Tables S24–S27) used the same versions and settings.

| model | version used | weights | training cut-off | inference settings |
|---|---|---|---|---|
| RareFold | git 9b43dca9 (2026-02-01) + one-line index fix in predict_sc.py (patch provided) | CC BY-NC (not redistributed) | 2021-09-30 | 3 recycles; deterministic |
| Boltz-2 | boltz 2.2.1 (PyPI; latest release) | boltz2_conf.ckpt (not redistributed) | 2023-06-01 | 200 sampling steps, 3 recycles, --use_potentials, seed 42; 5 diffusion samples (main), 1 (Tables S7–S8) |
| Chai-1 | chai_lab 0.6.1 (PyPI; latest release) | models_v2 (not redistributed) | 2021-01-12 | 200 diffusion steps, 3 trunk recycles, ESM embeddings, seed 42; 5 samples (main), 1 (Tables S7–S8). One 1189-residue chain (1061 residues observed), and eight further sites run on 12 GB cards, used a host-overflow allocator (identical settings) |
| AlphaFold 3 | v3.0.5 (latest tagged release) | af3.bin under the AlphaFold 3 Model Parameters Terms (not redistributed) | 2021-09-30 | --norun_data_pipeline, modelSeeds [42]; 5 diffusion samples (main), 1 (Tables S7–S8) |
| All | identical ColabFold MMseqs2 alignment (query row = canonical sequence), no templates, monomer input | | hold-out released ≥ 2025-07-01 | |

**Table S2.** Added-atom noise floor between independent crystal structures of the same site, split by crystal form (R25). Same form: identical space group, cell edges within 1 %, angles within 1°. Pairs whose ±5-residue backbones agree within 0.5 Å; codes with ≥ 5 pairs in each group.

| PTM code | pairs, same crystal form | median (Å) | pairs, different form | median (Å) | ratio | p (Mann–Whitney) |
|---|---|---|---|---|---|---|
| ALY | 11 | 0.64 | 19 | 2.58 | 4.02 | 0.014 |
| CAS | 15 | 1.60 | 10 | 0.73 | 0.46 | 0.35 |
| CGU | 17 | 0.41 | 27 | 0.83 | 2.02 | 0.48 |
| CME | 92 | 0.56 | 68 | 1.07 | 1.92 | 0.0015 |
| CSD | 48 | 0.24 | 42 | 0.34 | 1.40 | 0.047 |
| CSO | 140 | 0.27 | 91 | 0.45 | 1.66 | 8.8e-05 |
| CSS | 19 | 0.23 | 8 | 0.44 | 1.89 | 0.039 |
| CSX | 19 | 0.37 | 20 | 0.87 | 2.38 | 0.054 |
| FTR | 7 | 0.20 | 8 | 0.48 | 2.37 | 0.0077 |
| HIC | 12 | 0.33 | 14 | 0.93 | 2.78 | 0.029 |
| HYP | 6 | 0.18 | 52 | 0.23 | 1.29 | 0.21 |
| KCX | 61 | 0.33 | 67 | 0.40 | 1.21 | 0.079 |

| PTM code | pairs, same crystal form | median (Å) | pairs, different form | median (Å) | ratio | p (Mann–Whitney) |
| --- | --- | --- | --- | --- | --- | --- |
| LLP | 54 | 0.32 | 40 | 0.43 | 1.36 | 0.0012 |
| M3L | 8 | 0.94 | 15 | 1.37 | 1.46 | 0.43 |
| MLY | 111 | 0.34 | 162 | 1.31 | 3.88 | 1.3e-14 |
| MLZ | 55 | 0.53 | 5 | 0.86 | 1.62 | 0.21 |
| OCS | 44 | 0.32 | 29 | 0.30 | 0.93 | 0.3 |
| PCA | 45 | 0.12 | 71 | 0.28 | 2.37 | 0.00011 |
| PTR | 15 | 0.35 | 34 | 0.60 | 1.70 | 0.1 |
| SEP | 62 | 0.30 | 68 | 0.73 | 2.46 | 2.1e-05 |
| TPO | 25 | 0.40 | 50 | 0.27 | 0.68 | 0.064 |
| YCM | 18 | 0.77 | 17 | 1.99 | 2.58 | 0.0039 |
| YOF | 6 | 0.50 | 8 | 0.25 | 0.50 | 0.49 |

**Table S3.** Physical-validity audit of catastrophic placements (added-atom RMSD > 2 Å) by chemical class (R28): closest approach from added atoms to heavy atoms of any other residue.

| model | class | catastrophic placements | with clash (< 2.2 Å) | % | median closest approach (Å) |
| --- | --- | --- | --- | --- | --- |
| RareFold | oxidation | 23 | 6 | 26 | 2.64 |
| RareFold | methyl | 59 | 11 | 19 | 3.52 |
| RareFold | adduct | 11 | 7 | 64 | 1.55 |
| RareFold | phospho | 2 | 2 | 100 | 1.00 |
| RareFold | other | 15 | 15 | 100 | 0.69 |
| Boltz-2 | oxidation | 13 | 0 | 0 | 3.41 |
| Boltz-2 | methyl | 42 | 1 | 2 | 3.94 |
| Boltz-2 | adduct | 7 | 2 | 29 | 2.89 |
| Boltz-2 | phospho | 1 | 0 | 0 | 2.65 |
| Boltz-2 | other | 20 | 20 | 100 | 1.40 |
| Chai-1 | oxidation | 10 | 1 | 10 | 3.31 |
| Chai-1 | methyl | 40 | 0 | 0 | 3.64 |
| Chai-1 | adduct | 5 | 0 | 0 | 3.74 |
| Chai-1 | phospho | 1 | 0 | 0 | 3.30 |
| Chai-1 | other | 1 | 0 | 0 | 2.60 |
| AlphaFold 3 | oxidation | 10 | 0 | 0 | 3.55 |
| AlphaFold 3 | methyl | 40 | 0 | 0 | 3.69 |
| AlphaFold 3 | adduct | 5 | 0 | 0 | 3.33 |

| model | class | catastrophic placements | with clash (< 2.2 Å) | % | median closest approach (Å) |
|---|---|---|---|---|---|
| AlphaFold 3 | phospho | 1 | 0 | 0 | 3.10 |

*Post hoc (R43): covalent geometry of pyridoxal-lysine (LLP). In 19 of 20 Boltz-2 predictions at least one covalent bond of LLP deviates by more than 0.3 Å from the median of the deposited structures, and the C2 methyl carbon is detached (> 2 Å) in 6; RareFold, Chai-1 and AlphaFold 3: 0 of 20 (largest deviation 0.13 Å). Per-site values: results/r43_llp_geometry.tsv of the data package.*

**Table S4.** Association between residue pLDDT and added-atom error under three evaluation protocols (R23; one-sample predictions): after global Cα superposition of the whole chain (the protocol of the RareFold report), the same restricted to backbone-gated sites, and in the local residue frame used here. Spearman ρ; codes with ≥ 10 sites. Chai-1 and AlphaFold 3 rows use the one-sample runs, which cover the oxidation sites only.

| model | codes | ρ global superposition, all sites | ρ global, backbone-gated | ρ local frame, backbone-gated (this work) |
|---|---|---|---|---|
| RareFold | all codes | -0.47 (p=1.8e-10, n=163) | -0.28 (p=0.0015, n=125) | -0.16 (p=0.071, n=125) |
| RareFold | CME | -0.42 (p=0.23, n=10) | n=9 | n=9 |
| RareFold | CSO | -0.46 (p=0.02, n=25) | -0.44 (p=0.054, n=20) | -0.19 (p=0.42, n=20) |
| RareFold | LLP | -0.02 (p=0.95, n=20) | -0.12 (p=0.68, n=15) | -0.08 (p=0.77, n=15) |
| RareFold | MLY | -0.11 (p=0.45, n=49) | +0.09 (p=0.56, n=43) | +0.11 (p=0.49, n=43) |
| RareFold | MLZ | -0.17 (p=0.47, n=21) | -0.14 (p=0.58, n=19) | +0.02 (p=0.94, n=19) |
| RareFold | SEP | +0.08 (p=0.83, n=10) | n=1 | n=1 |
| Boltz-2 | all codes | -0.38 (p=4.5e-07, n=163) | -0.33 (p=3.3e-05, n=149) | -0.29 (p=0.00036, n=149) |
| Boltz-2 | CME | -0.45 (p=0.19, n=10) | -0.45 (p=0.19, n=10) | +0.35 (p=0.33, n=10) |
| Boltz-2 | CSO | -0.63 (p=0.00068, n=25) | -0.62 (p=0.0014, n=24) | -0.31 (p=0.13, n=24) |
| Boltz-2 | LLP | +0.23 (p=0.32, n=20) | +0.23 (p=0.32, n=20) | +0.30 (p=0.2, n=20) |
| Boltz-2 | MLY | -0.14 (p=0.34, n=49) | -0.14 (p=0.34, n=49) | -0.14 (p=0.34, n=49) |
| Boltz-2 | MLZ | +0.20 (p=0.39, n=21) | +0.20 (p=0.39, n=21) | +0.17 (p=0.46, n=21) |
| Boltz-2 | SEP | -0.08 (p=0.83, n=10) | n=3 | n=3 |
| Chai-1 | oxidation sites, one sample | -0.16 (p=0.37, n=35) | -0.12 (p=0.49, n=33) | -0.19 (p=0.29, n=33) |
| Chai-1 | CSO | -0.33 (p=0.1, n=25) | -0.32 (p=0.14, n=23) | -0.31 (p=0.15, n=23) |
| AlphaFold 3 | oxidation sites, one sample | -0.62 (p=6.5e-05, n=35) | -0.61 (p=0.00014, n=33) | -0.44 (p=0.011, n=33) |
| AlphaFold 3 | CSO | -0.67 (p=0.00023, n=25) | -0.68 (p=0.00028, n=24) | -0.53 (p=0.0083, n=24) |

**Table S5.** Crystal environment of oxidised Cys/Met sites (R24): heavy atoms of symmetry mates (lattice), ligands, metals or other chains within 5 Å of the target side chain in the experimental structure.

| model | oxidation sites | median (Å) | with lattice contact | median (Å) | without any contact* | median (Å) |
|---|---|---|---|---|---|---|
| RareFold | 28 | 2.94 | 2 | 3.14 | 19 | 3.15 |
| Boltz-2 | 32 | 1.51 | 3 | 2.25 | 20 | 1.34 |
| Chai-1 | 34 | 1.34 | 3 | 1.26 | 22 | 1.12 |

| model | oxidation sites | median (Å) | with lattice contact | median (Å) | without any contact* | median (Å) |
|---|---|---|---|---|---|---|
| AlphaFold 3 | 33 | 1.19 | 3 | 0.58 | 21 | 1.19 |

**Sites without lattice, ligand, metal or other-chain contacts (R24b). Lattice contacts alone could not be tested for the oxidation class (≤ 3 contact sites per model).*

**Table S5 (continued).** Post hoc (R42, R43): oxidation sites by the contacts of the modified residue within 5 Å in the crystal: none, crystal lattice only, or a ligand, metal or other chain (with or without lattice contacts). The predictions are monomeric, so these partners are absent from them.

| model | contacts of the modified residue in the crystal | oxidation sites | added atoms, median (Å) | catastrophic |
|---|---|---|---|---|
| RareFold | none within 5 Å | 19 | 3.15 | 16/19 (84 %) |
| RareFold | crystal lattice only | 2 | 3.14 | 2/2 (100 %) |
| RareFold | ligand, metal or other chain | 7 | 2.55 | 5/7 (71 %) |
| Boltz-2 | none within 5 Å | 20 | 1.34 | 6/20 (30 %) |
| Boltz-2 | crystal lattice only | 3 | 2.25 | 2/3 (67 %) |
| Boltz-2 | ligand, metal or other chain | 9 | 2.52 | 5/9 (56 %) |
| Chai-1 | none within 5 Å | 22 | 1.12 | 4/22 (18 %) |
| Chai-1 | crystal lattice only | 3 | 1.26 | 1/3 (33 %) |
| Chai-1 | ligand, metal or other chain | 9 | 2.33 | 5/9 (56 %) |
| AlphaFold 3 | none within 5 Å | 21 | 1.19 | 5/21 (24 %) |
| AlphaFold 3 | crystal lattice only | 3 | 0.58 | 0/3 (0 %) |
| AlphaFold 3 | ligand, metal or other chain | 9 | 2.13 | 5/9 (56 %) |

**Table S6.** All four models on every chemical class of the 173-site hold-out (R30; top-ranked of five samples for Boltz-2, Chai-1 and AlphaFold 3). Model medians are given per site and with each UniProt entry counted once (median of per-protein medians), the form used by the R30a rule. Methyl-lysine sites derive from six proteins (Table S12); phosphorylation sites are mostly peptides in complexes and rarely pass the backbone check.

| model | class | sites | UniProt | floor (Å) | oracle (Å) | model, site median (Å) | model, UniProt median (Å) | modal (Å) | S | > 2 Å (%) |
|---|---|---|---|---|---|---|---|---|---|---|
| RareFold | adduct | 11 | 9 | 0.85 | 1.16 | 5.48 | 5.48 | 2.68 | -1.64 | 100 |
| RareFold | methyl | 65 | 6 | 0.81 | 0.87 | 4.34 | 4.41 | 4.68 | 0.13 | 91 |
| RareFold | other | 16 | 16 | 0.36 | 0.54 | 12.45 | 12.45 | 2.74 | -4.42 | 94 |
| RareFold | oxidation | 28 | 20 | 0.32 | 0.40 | 2.94 | 2.65 | 2.52 | -0.39 | 82 |
| RareFold | persulfide | 2 | 2 | 0.24 | 0.17 | 4.64 | 4.64 | 1.43 | -2.54 | 100 |
| RareFold | phospho | 3 | 3 | 0.30 | 0.28 | 2.33 | 2.33 | 0.60 | -5.54 | 67 |
| Boltz-2 | acetyl | 1 | 1 | 2.05 | 0.75 | 9.02 | 9.02 | 1.93 | nan | 100 |
| Boltz-2 | adduct | 12 | 10 | 0.85 | 1.16 | 2.31 | 2.31 | 2.68 | 0.44 | 58 |
| Boltz-2 | methyl | 73 | 6 | 0.81 | 0.87 | 2.37 | 2.76 | 4.68 | 0.66 | 58 |

| model | class | sites | UniProt | floor (Å) | oracle (Å) | model, site median (Å) | model, UniProt median (Å) | modal (Å) | S | > 2 Å (%) |
|---|---|---|---|---|---|---|---|---|---|---|
| Boltz-2 | other | 23 | 23 | 0.36 | 0.54 | 4.91 | 4.91 | 2.74 | -1.04 | 87 |
| Boltz-2 | oxidation | 32 | 24 | 0.32 | 0.40 | 1.51 | 1.51 | 2.52 | 0.40 | 41 |
| Boltz-2 | persulfide | 2 | 2 | 0.24 | 0.17 | 0.68 | 0.68 | 1.43 | 0.59 | 0 |
| Boltz-2 | phospho | 7 | 4 | 0.30 | 0.28 | 1.27 | 1.01 | 0.60 | -0.07 | 14 |
| Chai-1 | adduct | 12 | 10 | 0.85 | 1.16 | 1.54 | 1.44 | 2.68 | 0.75 | 42 |
| Chai-1 | methyl | 73 | 6 | 0.81 | 0.87 | 2.17 | 2.08 | 4.68 | 0.69 | 55 |
| Chai-1 | other | 21 | 21 | 0.36 | 0.54 | 1.09 | 1.09 | 2.74 | 0.67 | 5 |
| Chai-1 | oxidation | 34 | 25 | 0.32 | 0.40 | 1.34 | 1.43 | 2.52 | 0.49 | 29 |
| Chai-1 | persulfide | 2 | 2 | 0.24 | 0.17 | 0.69 | 0.69 | 1.43 | 0.58 | 0 |
| Chai-1 | phospho | 7 | 4 | 0.30 | 0.28 | 0.88 | 0.78 | 0.60 | -0.28 | 14 |
| AlphaFold 3 | adduct | 12 | 10 | 0.85 | 1.16 | 1.73 | 1.73 | 2.68 | 0.65 | 42 |
| AlphaFold 3 | methyl | 73 | 6 | 0.81 | 0.87 | 2.12 | 2.12 | 4.68 | 0.69 | 55 |
| AlphaFold 3 | other | 22 | 22 | 0.36 | 0.54 | 0.60 | 0.60 | 2.74 | 0.97 | 0 |
| AlphaFold 3 | oxidation | 33 | 24 | 0.32 | 0.40 | 1.19 | 1.14 | 2.52 | 0.53 | 30 |
| AlphaFold 3 | persulfide | 2 | 2 | 0.24 | 0.17 | 0.38 | 0.38 | 1.43 | 0.83 | 0 |
| AlphaFold 3 | phospho | 7 | 4 | 0.30 | 0.28 | 0.68 | 0.69 | 0.60 | -0.24 | 14 |

**Table S7.** Discrimination of catastrophic errors by residue pLDDT (R26): AUROC with 95 % confidence intervals from a UniProt-clustered bootstrap (2 000 resamples), for the modified residue and for neighbouring canonical side chains (±8 residues) of the same predictions.

| model | sampling | modified residues | AUROC [95 % CI] | neighbouring canonical residues | AUROC [95 % CI] |
|---|---|---|---|---|---|
| RareFold | deterministic | 125 | 0.51 [0.33–0.70] | 1650 | 0.54 [0.51–0.59] |
| Boltz-2 | five samples (main) | 150 | 0.66 [0.58–0.77] | 1932 | 0.71 [0.67–0.76] |
| Chai-1 | five samples (main) | 149 | 0.69 [0.59–0.78] | 1942 | 0.86 [0.81–0.89] |
| AlphaFold 3 | five samples (main) | 149 | 0.73 [0.60–0.87] | 1936 | 0.87 [0.83–0.90] |
| Boltz-2 | one sample | 149 | 0.61 [0.54–0.73] | 1929 | 0.71 [0.67–0.76] |
| Chai-1 | one sample | 33 | 0.62 [0.44–0.80] | 428 | 0.84 [0.78–0.91] |
| AlphaFold 3 | one sample | 33 | 0.66 [0.44–0.95] | 428 | 0.81 [0.73–0.89] |

**Table S8.** Sensitivity to the number of diffusion samples (R20, R29): added-atom RMSD of oxidised Cys/Met for one sample versus the top-ranked of five, on common sites.

| model | common sites | 1 sample median (Å) | > 2 Å (%) | 5 samples median (Å) | > 2 Å (%) | Δ median (Å) | p (Wilcoxon) |
|---|---|---|---|---|---|---|---|
| Boltz-2 | 32 | 1.98 | 50 | 1.51 | 41 | -0.47 | 0.25 |
| Chai-1 | 33 | 1.28 | 39 | 1.33 | 27 | +0.05 | 0.79 |

| model | common sites | 1 sample median (Å) | > 2 Å (%) | 5 samples median (Å) | > 2 Å (%) | Δ median (Å) | p (Wilcoxon) |
| --- | --- | --- | --- | --- | --- | --- | --- |
| AlphaFold 3 | 33 | 1.41 | 30 | 1.19 | 30 | -0.22 | 0.54 |

**Table S9.** Pre-specified strata (R10, R7): buried (relative solvent accessibility < 20 %) versus exposed sites, and chain length, for oxidised Cys/Met (main predictions).

| model | stratum | sites | median added-atom RMSD (Å) | > 2 Å (%) |
| --- | --- | --- | --- | --- |
| RareFold | buried (RSA < 20 %) | 20 | 2.65 | 75 |
| RareFold | exposed | 8 | 3.82 | 100 |
| RareFold | chain ≤ 256 | 9 | 2.55 | 78 |
| RareFold | chain 257–600 | 16 | 3.39 | 81 |
| RareFold | chain > 600 | 3 | 2.74 | 100 |
| Boltz-2 | buried (RSA < 20 %) | 23 | 1.39 | 30 |
| Boltz-2 | exposed | 9 | 2.29 | 67 |
| Boltz-2 | chain ≤ 256 | 8 | 2.35 | 62 |
| Boltz-2 | chain 257–600 | 20 | 1.51 | 35 |
| Boltz-2 | chain > 600 | 4 | 0.72 | 25 |
| Chai-1 | buried (RSA < 20 %) | 25 | 1.43 | 28 |
| Chai-1 | exposed | 9 | 1.26 | 33 |
| Chai-1 | chain ≤ 256 | 9 | 0.96 | 33 |
| Chai-1 | chain 257–600 | 21 | 1.43 | 29 |
| Chai-1 | chain > 600 | 4 | 1.14 | 25 |
| AlphaFold 3 | buried (RSA < 20 %) | 24 | 1.43 | 33 |
| AlphaFold 3 | exposed | 9 | 0.58 | 22 |
| AlphaFold 3 | chain ≤ 256 | 9 | 0.80 | 11 |
| AlphaFold 3 | chain 257–600 | 20 | 1.56 | 40 |
| AlphaFold 3 | chain > 600 | 4 | 1.07 | 25 |

**Table S10.** Decision rules, each written into the dated project plan before the corresponding measurement (git history), and their outcomes. The original rule text (Uzbek) is in the data package.

| rule | written | pre-specified criterion (before the corresponding measurement) | outcome |
| --- | --- | --- | --- |
| R1 | 2026-11-21 | Hold-out ≥ 150 sites after filtering → proceed; 100–150 → relax resolution to 2.5 Å; < 100 → case study | 176 valid sites (173 after the chain-key correction of 2026-12-03) → proceed |
| R1b | 2026-11-21 | ≥ 40 matched experimental pairs → pair analysis as a main figure | 2 130 pairs; demoted to a control by R5 |
| R2c | 2026-11-21 | Models judged against three model-free lines (floor, pre-cutoff oracle rotamer, modal rotamer) | Applied (Fig. 1, Table 1) |

| rule | written | pre-specified criterion (before the corresponding measurement) | outcome |
| --- | --- | --- | --- |
| R5 | 2026-11-21 | Experimental shift of parent atoms upon modification must exceed 1.5× the noise floor to be a main figure | 0.9× for oxidised Cys/Met → no signal; figure demoted |
| R5b | 2026-11-21 | Experimental pairs compared only if the ±5-residue backbone window agrees within 0.5 Å | Applied; removed a 3.24 Å phospho artefact |
| R6 | 2026-11-21 | RMSD split into parent and added atoms; added atoms decide | Applied |
| R6a–e | 2026-11-22 | Local residue frame with symmetry correction; separate floors for parent and added atoms; R6d: parent atoms mod vs canon < 0.25 Å → modification does not perturb parent prediction | Applied; R6d met by AlphaFold 3 (0.22), not by RareFold (0.48), Boltz-2 (0.28), Chai-1 (0.34) (one-sample predictions with the corrected parent-residue inputs, 2026-12-02) |
| R6 ladder | 2026-11-22 | R6a ≤ 1.5×floor (0.45 Å); R6b-strong 0.45–0.82 Å and S ≥ 0.85; R6b-weak 0.82 Å to modal − 0.3 Å; R6c ≥ modal − 0.3 Å | Oxidised Cys/Met: the three all-atom models R6b-weak (Boltz-2 1.51, Chai-1 1.34, AlphaFold 3 1.19 Å; five samples); RareFold R6c (2.94 Å, not below the model-free guess 2.52 Å minus 0.3 Å; v7, after the rotamer-library correction). The 0.45 Å bound was computed from the floor estimate at the time (0.30 Å); with the final floor (0.32 Å) it is 0.48 Å, which changes no verdict. |
| R3a | 2026-11-22 | Within-code Spearman $\rho$(pLDDT, added-atom RMSD); $\lvert\rho\rvert < 0.30$ or $p \geq 0.05$ → pLDDT does not resolve error; pooling codes forbidden | Within CSO all three all-atom models show a weak association of similar size ($\rho = -0.35$ to $-0.43$, $p$ = 0.04–0.09; AlphaFold 3 alone reaches $p < 0.05$); RareFold −0.19 ($p$ 0.42) |
| R3b | 2026-11-22 | Median ΔpLDDT (canon − mod) > 15 at correctly placed sites → token penalty | Not met (median -0.3 to 2.5 at correctly placed sites, one-sample predictions, all classes) → no token penalty |
| R7/R12 | 2026-11-22 | Report length strata (≤ 256, 257–600, > 600) without filtering; compare length within one code | Reported (Table S9) |
| R8 | 2026-11-22 | Leakage per site: clean / seen / unknown (modification at the same UniProt site before cutoff); unknown excluded | All targets clean |
| R9 | 2026-11-22 | Statistics at unique UniProt-site level | Applied (cluster-robust tests and bootstrap) |
| R10 | 2026-11-22 | Burial (RSA < 20 %) strata mandatory; main claim on buried sites | Buried oxidation sites: RareFold 2.65, Boltz-2 1.39, Chai-1 1.43, AlphaFold 3 1.43 Å — all-atom models R6b-weak, RareFold R6c; exposed sites reported separately (Table S9) |
| R11 | 2026-11-22 | Results by chemical class; main biological claim only for oxidation (CSO, CSD, OCS, MHO) | Applied |
| R13 | 2026-11-22 | No claim that PTMs never move parent atoms; restricted to ordered, high-resolution, backbone-matched pairs | Applied in wording |
| R14 | 2026-11-22 | Burial vs floor spread: $\rho \geq 0.50$, $p < 0.01$ across codes, confirmed within one code | Across codes $\rho = 0.59$ ($p = 0.006$); within-code control failed → no causal claim |
| R15 | 2026-11-22 | Report success (≤ 1.5×floor) and catastrophic (> 2 Å) fractions next to every median | Applied (Table 1) |
| R16 | 2026-11-22 | Verify the expected modification at the target position of every input | 26/202 sites excluded |
| R17 | 2026-11-22 | Atom completeness per model and code; codes with < 100 % completeness excluded from the main claim | Boltz-2 omits OD2 of OCS (2/2 sites) → excluded |

| rule | written | pre-specified criterion (before the corresponding measurement) | outcome |
| --- | --- | --- | --- |
| R18 | 2026-11-22 | Side chains evaluated only where the ±5-residue predicted backbone is within 1.0 Å | Applied; failing sites reported separately. Implementation corrected after the external review (2026-12-02): the gate had been computed on the unmodified (parent-residue) prediction and is now computed on the prediction being scored, as the rule states. Oxidation sites passing, gate on scored / unmodified prediction (corrected inputs): RareFold 28/29, Boltz-2 32/32, Chai-1 34/33, AlphaFold 3 33/33. |
| R19 | 2026-11-22 | Report GPU memory requirements | Reported (Section 4.3) |
| R20 | 2026-11-22 | Boltz-2 five vs one diffusion sample: $\lvert\Delta \text{ median}\rvert \geq 0.30$ Å → five-sample result enters the main table | $\Delta = -0.47$ Å after R17 → five samples (first computed as $-0.30$ Å before R17 was applied) |
| R21 | 2026-11-22 | Memorisation: ≥ 20 tier-3-seen sites; $\Delta \geq 0.50$ Å and $p < 0.05$ → memorisation effect | $n = 17 < 20$ → no verdict; descriptive only |
| R22 | 2026-11-22 | Chai-1: neighbours ≤ 0.50 Å and added atoms > 0.82 Å → class problem; catastrophic errors at pLDDT ≥ 70 in ≥ 50 % → silent overconfidence | Neighbours 0.25 Å, added atoms 1.34 Å → PTM-specific gap (class problem); 100 % of catastrophic placements at pLDDT ≥ 70 → silent overconfidence |
| R23 | 2026-11-22 | $\rho_{global} \leq -0.30$ and $\lvert\rho_{local}\rvert < 0.30$ and $\lvert\rho_{global,gated}\rvert < 0.30$ → global calibration reflects fold errors | No verdict for any model (gated global $\rho \leq -0.30$ or global $\rho > -0.30$); described in Table S4 |
| R24 | 2026-11-22 | Lattice-contact vs contact-free sites: $\Delta \geq 0.50$ Å and $p < 0.05$ → crystal environment contributes; R24b: rung unchanged without any-contact sites | Lattice contacts do not explain error (RareFold, Boltz-2; too few contact sites for Chai-1, AlphaFold 3); R24b: rung unchanged for all four |
| R25 | 2026-11-22 | Floor different/same crystal form ratio ≥ 1.5 and $p < 0.05$ → crystal environment raises the floor | Oxidation 1.31 → insensitive; methyl/acetyl 3.64 → raises; all 1.73 |
| R26 | 2026-11-22 | AUROC upper CI < 0.70 → pLDDT does not discriminate catastrophic errors (cluster bootstrap) | No verdict for any model (PTM AUROC upper CI ≥ 0.70) |
| R27 | 2026-11-22 | AlphaFold 3 under the same thresholds as R22 | Neighbours 0.23 Å, added atoms 1.19 Å → PTM-specific gap; 90 % of catastrophic placements at pLDDT ≥ 70 → silent overconfidence |
| R28 | 2026-11-23 | Clash (< 2.2 Å) fraction among catastrophic placements: < 10 % → wrong rotamer selection; ≥ 25 % → physically invalid | Boltz-2 0/13 and AlphaFold 3 0/10 clash → wrong rotamer selection; Chai-1 1/10 (10 %) → no verdict; RareFold 6/23 (26 %) → physically invalid |
| R29 | 2026-11-23 | Five diffusion samples for Boltz-2, Chai-1 and AlphaFold 3 (top-ranked by each model's own score); neighbour and canonical-calibration controls in the same prediction | Applied (main results); one-sample results in Tables S7–S8 |

| rule | written | pre-specified criterion (before the corresponding measurement) | outcome |
| --- | --- | --- | --- |
| R30 | 2026-11-23 | Chai-1, AlphaFold 3 (five samples) and Boltz-2 (five samples) on the remaining 139 sites; generality verdict across chemical classes (R30a) | No generality claim (scenario b). A PTM-specific gap in all three all-atom models (neighbours ≤ 0.50 Å, added atoms > 2 × oracle) outside oxidation only for methyl (6 UniProt); 'other' (mainly LLP) model-dependent (Boltz-2 4.91 Å vs AlphaFold 3 0.60 Å); adduct: no all-atom model above 2 × oracle (Boltz-2 2.31 vs 2.32 Å; v7, after the corrections of Section 4.5); phospho/persulfide n < 10. R30a amendment (≥ 5 UniProt, UniProt-level median) written before measurement. R30b: at pLDDT ≥ 90, catastrophic PTM vs whole canonical side chains 46/6.4 %, 25/2.4 %, 24/2.3 % (Boltz-2/Chai-1/AlphaFold 3); against matched distal atoms (R34, Table S14) 13.0 %, 5.3 %, 5.9 %. |
| R31 | 2026-11-23 | Sampling vs ranking: among top-ranked catastrophic sites (> 2 Å), fraction with any of five samples ≤ 1.0 Å; ≥ 50 % ranking problem, ≤ 20 % sampling problem; best-of-5 diagnostic only | Sampling problem in all three all-atom models (oxidation: Boltz-2 2/13, Chai-1 1/10, AlphaFold 3 2/10; all classes 13 %, 7 %, 7 %) |
| R32 | 2026-11-24 | Methyl class origin from deposited metadata: chemical if ≥ 50 % of chain lysines methylated or reductive-methylation text; biological if UniProt annotates the position; ≥ 50 % chemical proteins ⇒ class renamed chemically dimethylated surface lysines | Chemical 1/6 proteins ⇒ reported as k/n. Post hoc: all UniProt methylation annotations are PDB-derived (ECO:0007829), so no protein has independent evidence of biological methylation; no biological claim is made for the class (Table S12) |
| R33 | 2026-11-25 | Deviation, not a pre-registered rule: the three site filters named in the plan (occupancy 1.0 at the modified residue, residue B-factor below twice the structure median, chain ≤ 800 residues) were found, while the manuscript was being prepared, not to have been implemented when the site list was rebuilt from the full hold-out; the sensitivity analysis on the subset meeting all three was specified before it was run | Strict subset 20–24 oxidation sites in 12–16 proteins: added-atom medians 3.15 (RareFold), 1.95 (Boltz-2), 1.39 (Chai-1), 1.05 (AlphaFold 3) Å; every verdict unchanged (Table S13) |
| R34 | 2026-11-25 | Matched distal control: neighbouring canonical atoms beyond Cγ (δ and further); per-site added − distal, UniProt-bootstrap CI lower bound > 0 → PTM-specific gap upheld; catastrophic rate at pLDDT ≥ 90 PTM vs distal atoms, ratio CI lower bound ≤ 1 → no 'more often' claim | Gap upheld in all three all-atom models (oxidation: distal 0.35–0.38 Å, added − distal +0.81 to +1.22 Å, CI > 0). Ratio at pLDDT ≥ 90: all classes 3.6–4.7× (CI lower 1.5–2.6); oxidation Boltz-2 2.3× [1.1–4.0], Chai-1 and AlphaFold 3 CI include 1 → no claim (Table S14) |
| R35 | 2026-11-25 | Electron density (PDBe 2mFo−DFc, mFo−DFc): reference supported if ≥ 1.0σ and no mFo−DFc ≤ −3σ; prediction supported if mFo−DFc ≥ +3σ; ≥ 75 % of catastrophic placements 'reference supported, prediction not' → density supports the deposited rotamer; ≥ 25 % 'prediction supported' → ambiguous reference | 28/33 (85 %) reference supported and prediction not; 0/33 prediction supported → density supports the deposited rotamer; 3 weak references, excluding them changes no median by more than 0.07 Å (Table S15) |
| R36 | 2026-11-25 | Added-atom pLDDT (models reporting per-atom values): AUROC CI lower ≥ 0.70 (all classes) → recommend as warning; ≥ 50 % of catastrophic placements at added-atom pLDDT ≥ 90 → atom-level confidence also fails | AlphaFold 3 AUROC 0.77 [0.65–0.91], Chai-1 0.72 [0.65–0.80] → no recommendation; catastrophic at added-atom pLDDT ≥ 90: 0/56 and 1/57 → no 'also fails' claim; Boltz-2 reports one value per residue (Table S16) |
| R37 | 2026-11-25 | Four further seeds (25 samples) at oxidation sites; fraction of seed-42 catastrophic sites with any sample ≤ 1.0 Å: ≤ 20 % sampling problem across seeds, ≥ 50 % ranking problem | Rescue among 25 samples: Boltz-2 4/13 (31 %), Chai-1 2/10 (20 %), AlphaFold 3 4/10 (40 %) → sampling problem across seeds for Chai-1; intermediate for Boltz-2 and AlphaFold 3 ('within one seed' wording). Best-of-25 median 0.84/0.49/0.48 Å; top-ranked of 25 1.55/1.42/1.15 Å, no better than of five (Table S17) |

| rule | written | pre-specified criterion (before the corresponding measurement) | outcome |
| --- | --- | --- | --- |
| R38 | 2026-11-25 | UniProt modified-residue annotation of oxidation sites; proteins with non-PDB evidence counted (descriptive) | 0/25 proteins with evidence independent of the PDB; 10 PDB-derived annotations, 15 none (Table S18) |
| R39 | 2026-11-25 | Sulfur configuration of methionine sulfoxide at all MHO sites: sign of the signed volume (CG−SD)·((CE−SD)×(OD1−SD)) in prediction vs crystal (descriptive; written after one inverted site was seen in the Fig. 3C example) | Boltz-2 inverted at 2/2 sites, AlphaFold 3 at 1/2, Chai-1 and RareFold 0/2; both crystal configurations match the CCD ideal (Table S19) |
| R44 | 2026-12-03 | Before any prediction: independent replication set (X-ray ≤ 2.0 Å, released 2023-07-01 to 2025-06-30, tier-3 clean, sites not in the primary census), Boltz-2, Chai-1 and AlphaFold 3 with the primary settings; oxidation verdict by the rule of Table 2 | Amended before any run (R44a, R44b) |
| R44a | 2026-12-03 | Before any run (preflight and external review): window 2024-01-02 to 2025-06-30, after the Boltz-2 validation set; RareFold excluded (validation set after its cut-off); primary stratum CSO+CSD on identical sites, OCS and LLP secondary; verdict: (i) added-atom excess over matched distal canonical atoms, UniProt-clustered 95 % CI above zero, and (ii) neighbours ≤ 0.50 Å and UniProt-level added-atom median above 2 × oracle, in all three models; partial, not replicated and inconclusive (< 10 proteins) defined | Refined by R44b |
| R44b | 2026-12-03 | Before the full run (pilot and second external review): census keyed by author chain identifier; altloc check before the runs; each model on the sites passing its own backbone check; one continuous CSO+CSD oracle (median over verified sites); sensitivity analyses, secondary strata and a pooled table reported beside, never instead of, the verdict | Partial: (i) met by all three models (d +1.25, +0.82, +0.51 Å); (ii) met by Boltz-2 and Chai-1, not by AlphaFold 3 (1.00 vs 1.19 Å) (Table 3, Tables S24–S27) |
| R40 | 2026-12-02 | POST HOC (external review). Leakage of the 176 hold-out sites (173 after the chain-key correction of 2026-12-03) against each model's own training cut-off: same UniProt entry (SIFTS) and homologue ≥ 30 % identity (RCSB sequence search); results stratified by protein novelty | Gap not explained by familiarity: neighbours and added atoms are placed alike in proteins with and without an earlier structure (Table S22) |
| R41 | 2026-12-02 | POST HOC (external review). Alternate-conformer oxidation sites scored against every modified conformer; minimum reported | One or two catastrophic placements per model rescued; no verdict changes (Table S20) |
| R42 | 2026-12-02 | POST HOC (external review). Confidence analysis (R34) by class, without methyl-lysine and counting each protein once; canonical control by chemistry; parent-atom displacement in the modified prediction; contacts | Does not change the pre-specified R34 verdicts; excess over canonical atoms without methyl-lysine clear for Boltz-2, borderline for Chai-1, absent for AlphaFold 3 (Tables S5, S21, S23) |
| R43 | 2026-12-02 | POST HOC (independent reading of the final draft). Oxidation sites split by contact type (ligand, metal or other chain; lattice only; none); lysine and δ-position canonical atoms as comparators in the confidence analysis; agreement between the all-atom models on failing sites; covalent geometry of pyridoxal-lysine | Catastrophic at 5/9, 5/9 and 5/9 sites with a ligand, metal or other chain; contact-free sites keep the gap (Table S5). Lysine of the methyl-lysine proteins at pLDDT ≥ 90: 41 %, 7 %, 18 % catastrophic (Table S23). 5 oxidation sites fail in all three all-atom models (Spearman $\rho$ 0.36–0.64). Boltz-2 distorts LLP bonds at 19/20 sites (Table S3) |

**Table S11.** Sampling versus ranking (R31). For sites catastrophic in the top-ranked sample, the fraction for which any of the five diffusion samples lies within 1.0 Å of the crystal (pre-set: ≥ 50 % ranking problem, ≤ 20 % sampling problem; verdict for oxidation only). Best-of-5 is a diagnostic oracle, not a usable selection.

| model | class | sites | catastrophic (top-ranked) | rescued by any sample ≤ 1 Å | rescued (%) | median top-ranked (Å) | median best-of-5 (Å) | best-of-5 > 2 Å (%) | median spread max − min (Å) |
| --- | --- | --- | --- | --- | --- | --- | --- | --- | --- |
| Boltz-2 | oxidation | 32 | 13 | 2 | 15 | 1.51 | 1.13 | 25 | 0.80 |
| Boltz-2 | acetyl | 1 | 1 | 0 | 0 | 9.02 | 7.91 | 100 | 1.59 |

| model | class | sites | catastrophic (top-ranked) | rescued by any sample ≤ 1 Å | rescued (%) | median top-ranked (Å) | median best-of-5 (Å) | best-of-5 > 2 Å (%) | median spread max − min (Å) |
| --- | --- | --- | --- | --- | --- | --- | --- | --- | --- |
| Boltz-2 | adduct | 12 | 7 | 0 | 0 | 2.31 | 1.61 | 33 | 1.26 |
| Boltz-2 | methyl | 73 | 42 | 9 | 21 | 2.37 | 1.25 | 30 | 1.67 |
| Boltz-2 | other | 23 | 20 | 0 | 0 | 4.91 | 3.86 | 87 | 1.43 |
| Boltz-2 | persulfide | 2 | 0 | 0 | – | 0.68 | 0.63 | 0 | 0.20 |
| Boltz-2 | phospho | 7 | 1 | 0 | 0 | 1.27 | 0.70 | 0 | 0.52 |
| Boltz-2 | all classes | 150 | 84 | 11 | 13 | 2.32 | 1.42 | 37 | 1.19 |
| Chai-1 | oxidation | 34 | 10 | 1 | 10 | 1.34 | 0.85 | 18 | 0.96 |
| Chai-1 | adduct | 12 | 5 | 0 | 0 | 1.54 | 1.15 | 25 | 0.68 |
| Chai-1 | methyl | 73 | 40 | 3 | 8 | 2.17 | 1.66 | 33 | 1.04 |
| Chai-1 | other | 21 | 1 | 0 | 0 | 1.09 | 1.06 | 5 | 0.36 |
| Chai-1 | persulfide | 2 | 0 | 0 | – | 0.69 | 0.28 | 0 | 0.58 |
| Chai-1 | phospho | 7 | 1 | 0 | 0 | 0.88 | 0.79 | 14 | 0.31 |
| Chai-1 | all classes | 149 | 57 | 4 | 7 | 1.69 | 1.29 | 23 | 0.84 |
| AlphaFold 3 | oxidation | 33 | 10 | 2 | 20 | 1.19 | 0.78 | 18 | 0.43 |
| AlphaFold 3 | adduct | 12 | 5 | 0 | 0 | 1.73 | 1.18 | 25 | 0.93 |
| AlphaFold 3 | methyl | 73 | 40 | 2 | 5 | 2.12 | 1.74 | 34 | 1.17 |
| AlphaFold 3 | other | 22 | 0 | 0 | – | 0.60 | 0.56 | 0 | 0.14 |
| AlphaFold 3 | persulfide | 2 | 0 | 0 | – | 0.38 | 0.31 | 0 | 0.15 |
| AlphaFold 3 | phospho | 7 | 1 | 0 | 0 | 0.68 | 0.67 | 14 | 0.10 |
| AlphaFold 3 | all classes | 149 | 56 | 4 | 7 | 1.58 | 1.06 | 23 | 0.69 |

**Table S12.** Origin of methylation for the methyl-lysine class (R32), from deposited metadata only, summarised. A site counts as chemical if ≥ 50 % of the lysines of its chain are methylated or the entry text mentions reductive methylation, and as biological if UniProt annotates methylation at that position. Every UniProt annotation found carries evidence code ECO:0007829 (imported from PDB structures), so the biological label is not independent of the deposited structures and the class is described as deposited. One of the six proteins meets the chemical criterion. Per-site rows for all 73 sites: r32_methyl_origin.tsv in the data package. Post hoc (R42): UniProt Q25252 contributes 44 of the 73 sites with 49 % of its lysines methylated, just below the 50 % threshold; without it the 'biological' label covers 8 sites in 2 proteins (added-atom medians 1.36, 1.86, 2.36 Å for Boltz-2, Chai-1 and AlphaFold 3).

| level | category | n | note |
| --- | --- | --- | --- |
| site (n = 73) | chemical: ≥ 50 % of the lysines of the chain methylated | 11 | criterion (i) |
| site (n = 73) | chemical: entry text mentions reductive methylation | 0 | criterion (ii) |
| site (n = 73) | biological: UniProt annotates methylation at the position | 46 | every such annotation carries ECO:0007829 (imported from PDB structures) |
| site (n = 73) | undetermined | 16 | neither criterion met |
| protein (n = 6) | chemical by the pre-specified criterion | 1 | Q55410, methylated lysine fraction 0.83 |
| protein (n = 6) | evidence of biological methylation independent of the PDB | 0 | – |

**Table S13.** Sensitivity of the main oxidised Cys/Met results to the three site filters listed in the plan but not implemented (post hoc): occupancy 1.0 at the modified residue (heavy atoms, conformer used), mean residue B-factor below twice the structure median, chain length ≤ 800 residues. 'PTM-specific gap' applies the pre-set rule (neighbours ≤ 0.50 Å and added atoms > 2 × oracle, 0.80 Å). Per-site values for all hold-out sites are in dataset/site_qc.tsv of the data package.

| Model | Set | Sites (proteins) | Added atoms, median (Å) | Catastrophic (> 2 Å) | Neighbouring canonical (Å) | R6 verdict | PTM-specific gap (R22a/R27a) |
| --- | --- | --- | --- | --- | --- | --- | --- |
| RareFold | all sites (main analysis) | 28 (20) | 2.94 | 82 % | 2.12 | ≥ guess | — |
| RareFold | occupancy 1.0, B < 2 × median, chain ≤ 800 | 20 (12) | 3.15 | 75 % | 2.16 | ≥ guess | — |
| Boltz-2 | all sites (main analysis) | 32 (24) | 1.51 | 41 % | 0.24 | between guess and oracle | yes |
| Boltz-2 | occupancy 1.0, B < 2 × median, chain ≤ 800 | 22 (15) | 1.95 | 50 % | 0.22 | between guess and oracle | yes |
| Chai-1 | all sites (main analysis) | 34 (25) | 1.34 | 29 % | 0.25 | between guess and oracle | yes |
| Chai-1 | occupancy 1.0, B < 2 × median, chain ≤ 800 | 24 (16) | 1.39 | 29 % | 0.24 | between guess and oracle | yes |
| AlphaFold 3 | all sites (main analysis) | 33 (24) | 1.19 | 30 % | 0.23 | between guess and oracle | yes |
| AlphaFold 3 | occupancy 1.0, B < 2 × median, chain ≤ 800 | 23 (15) | 1.05 | 30 % | 0.23 | between guess and oracle | yes |

**Table S14.** Matched distal control (R34). The added atoms lie at the distal end of the side chain, so the canonical control is repeated on the heavy atoms beyond Cγ (δ and further) of neighbouring residues (±8) that have them (Arg, Asn, Asp, Gln, Glu, His, Ile, Leu, Lys, Met, Phe, Trp, Tyr), in the same predictions, local frame and symmetry handling. Medians of per-site values with 95 % confidence intervals from a UniProt-clustered bootstrap (10 000 resamples; ratios 2 000). Catastrophic: RMSD > 2 Å; residue pLDDT for both PTM and canonical points.

| model | class | sites (proteins) | added atoms, median (Å) | neighbours, whole side chain (Å) | neighbours, distal atoms (Å) [95 % CI] | added − distal per site, median (Å) [95 % CI] | R34a | catastrophic at pLDDT ≥ 90: PTM (n) | distal canonical atoms (n) | ratio [95 % CI] | R34b |
| --- | --- | --- | --- | --- | --- | --- | --- | --- | --- | --- | --- |
| RareFold | oxidised Cys/Met | 28 (20) | 2.94 | 2.12 | 2.99 [2.75–3.15] | +0.40 [-0.53, +0.78] | — | 82 % (17) | 75.0 % (164) | 1.1 [0.9–1.4] | descriptive |
| RareFold | all classes | 125 (53) | 4.33 | 2.10 | 3.00 [2.89–3.13] | +1.53 [+0.94, +1.97] | — | 93 % (54) | 77.4 % (623) | 1.2 [1.1–1.3] | descriptive |
| Boltz-2 | oxidised Cys/Met | 32 (24) | 1.51 | 0.24 | 0.38 [0.31–0.54] | +1.22 [+0.80, +1.68] | gap upheld | 33 % (24) | 14.2 % (239) | 2.3 [1.1–4.0] | higher |
| Boltz-2 | all classes | 150 (67) | 2.32 | 0.21 | 0.36 [0.33–0.40] | +1.80 [+1.40, +2.17] | — | 46 % (82) | 13.0 % (1127) | 3.6 [2.6–4.6] | higher |
| Chai-1 | oxidised Cys/Met | 34 (25) | 1.34 | 0.25 | 0.38 [0.32–0.53] | +0.83 [+0.43, +1.46] | gap upheld | 25 % (20) | 6.7 % (224) | 3.7 [0.6–10.2] | not shown (CI includes 1) |
| Chai-1 | all classes | 149 (65) | 1.69 | 0.22 | 0.38 [0.33–0.40] | +1.29 [+0.81, +1.46] | — | 25 % (56) | 5.3 % (968) | 4.7 [1.8–8.7] | higher |
| AlphaFold 3 | oxidised Cys/Met | 33 (24) | 1.19 | 0.23 | 0.35 [0.31–0.42] | +0.81 [+0.46, +1.53] | gap upheld | 23 % (26) | 7.8 % (230) | 2.9 [0.7–5.3] | not shown (CI includes 1) |

| model | class | sites (proteins) | added atoms, median (Å) | neighbours, whole side chain (Å) | neighbours, distal atoms (Å) [95 % CI] | added − distal per site, median (Å) [95 % CI] | R34a | catastrophic at pLDDT ≥ 90: PTM (n) | distal canonical atoms (n) | ratio [95 % CI] | R34b |
| --- | --- | --- | --- | --- | --- | --- | --- | --- | --- | --- | --- |
| AlphaFold 3 | all classes | 149 (65) | 1.58 | 0.21 | 0.36 [0.31–0.39] | +1.18 [+0.59, +1.36] | — | 24 % (84) | 5.9 % (965) | 4.0 [1.5–7.0] | higher |

**Table S15.** Electron density at oxidised Cys/Met sites (R35). PDBe 2mFo−DFc and mFo−DFc maps, σ = map RMS over the unit cell, trilinear interpolation at the deposited added atoms (conformer A) and at each model's top-ranked added atoms after superposition of the ±5-residue N/CA/C window. Reference supported: mean 2mFo−DFc ≥ 1.0σ and no mFo−DFc ≤ −3.0σ. Prediction supported: mFo−DFc ≥ +3.0σ at a predicted added atom. Weak references: CSD_9rgu_D_225, CSO_9qxq_A_844, CSO_9s7x_A_54. Per-site values: results/r35_density.tsv of the data package.

| model | oxidation sites | catastrophic placements | reference supported, prediction not | prediction supported (mFo−DFc ≥ +3σ) | weak reference | 2mFo−DFc at deposited added atoms, median (σ) | 2mFo−DFc at predicted added atoms, median (σ) | max mFo−DFc at predicted atoms (σ) | modelled water ≤ 1.2 Å from predicted atom | median added-atom RMSD, all / supported references (Å) | catastrophic %, all / supported references |
| --- | --- | --- | --- | --- | --- | --- | --- | --- | --- | --- | --- |
| RareFold | 28 | 23 | 20 | 0 | 3 | 1.94 | -0.57 | 2.0 | 0 | 2.94 / 2.74 | 82 / 80 |
| Boltz-2 | 32 | 13 | 11 | 0 | 2 | 2.12 | 0.19 | 1.8 | 1 | 1.51 / 1.45 | 41 / 38 |
| Chai-1 | 34 | 10 | 9 | 0 | 1 | 1.95 | -0.28 | 1.8 | 1 | 1.34 / 1.33 | 29 / 29 |
| AlphaFold 3 | 33 | 10 | 8 | 0 | 2 | 1.95 | 0.05 | 2.4 | 0 | 1.19 / 1.12 | 30 / 27 |

**Table S16.** Atom-level confidence of the added atoms (R36). Mean pLDDT over the added atoms for models that report per-atom values (AlphaFold 3, Chai-1; Boltz-2 reports one value per residue). AUROC for catastrophic placements (RMSD > 2 Å) with 95 % confidence intervals from a UniProt-clustered bootstrap (2 000 resamples). Pre-set: recommendation only if the lower bound is ≥ 0.70.

| model | class | sites | added-atom pLDDT, median | residue pLDDT, median | sites with added-atom pLDDT ≥ 90 (catastrophic) | catastrophic placements | of which added-atom pLDDT ≥ 90 | of which ≥ 70 | AUROC, added-atom pLDDT [95 % CI] | AUROC, residue pLDDT |
| --- | --- | --- | --- | --- | --- | --- | --- | --- | --- | --- |
| Chai-1 | oxidised Cys/Met | 34 | 73.7 | 91.3 | 1 (0 %) | 10 | 0 | 6 | 0.65 [0.46–0.86] | 0.61 |
| Chai-1 | all classes | 149 | 70.3 | 88.3 | 21 (5 %) | 57 | 1 | 19 | 0.72 [0.65–0.80] | 0.69 |
| AlphaFold 3 | oxidised Cys/Met | 33 | 82.7 | 93.5 | 3 (0 %) | 10 | 0 | 8 | 0.68 [0.43–0.96] | 0.60 |
| AlphaFold 3 | all classes | 149 | 79.5 | 91.1 | 30 (0 %) | 56 | 0 | 40 | 0.77 [0.65–0.91] | 0.73 |

**Table S17.** Additional seeds at oxidised Cys/Met sites (R37): four further seeds with five diffusion samples each (25 samples per site including seed 42). Rescue: a seed-42 top-ranked catastrophic site with any of the 25 samples within 1.0 Å. Best-of-25 is a diagnostic, not a selection available to users; the main tables keep the seed-42 top-ranked sample.

| model | oxidation sites | catastrophic, seed-42 top-ranked | rescued within 5 samples (seed 42) | rescued within 25 samples (5 seeds) | best of 25, median (Å) | best of 25, > 2 Å (%) | top-ranked of 25 by own score, median (Å) | top-ranked of 25, > 2 Å (%) | R37 verdict |
| --- | --- | --- | --- | --- | --- | --- | --- | --- | --- |
| Boltz-2 | 32 | 13 | 2 | 4 (31 %) | 0.84 | 16 | 1.55 | 38 | intermediate: sampling problem within one seed |
| Chai-1 | 34 | 10 | 1 | 2 (20 %) | 0.49 | 6 | 1.42 | 35 | sampling problem across seeds |
| AlphaFold 3 | 33 | 10 | 2 | 4 (40 %) | 0.48 | 12 | 1.15 | 24 | intermediate: sampling problem within one seed |

**Table S18.** UniProt annotation of the oxidised Cys/Met sites (R38), summarised. ECO:0007829 marks annotations imported from PDB structures. No protein has evidence for the oxidation that is independent of the PDB. Per-site rows for all 34 sites, with the mapped UniProt position, entry type and evidence code: r38_ox_origin.tsv in the data package.

| level | category | n |
| --- | --- | --- |
| site (n = 34) | UniProt modified-residue annotation present, evidence ECO:0007829 only (imported from PDB) | 12 |
| site (n = 34) | no modified-residue annotation at the mapped UniProt position | 22 |
| protein (n = 25) | annotation present, PDB-derived evidence only | 10 |
| protein (n = 25) | no annotation | 15 |
| protein (n = 25) | evidence for the oxidation independent of the PDB | 0 |

**Table S19.** Sulfur configuration of methionine sulfoxide (R39). Signed volume $V = (CG - SD) \cdot ((CE - SD) \times (OD1 - SD))$ of the top-ranked prediction and of the crystal ($|V| < 1.0$ $Å^3$ would be undetermined); its sign fixes the sulfoxide diastereomer. The CCD ideal coordinates of MHO give $V = +3.85$ $Å^3$. Descriptive analysis, specified after one inverted site was seen while choosing the example of Fig. 3C.

| model | site | added-atom RMSD (Å) | signed volume, crystal ($Å^3$) | signed volume, prediction ($Å^3$) | prediction vs crystal | crystal vs CCD ideal |
| --- | --- | --- | --- | --- | --- | --- |
| RareFold | MHO_9iux_A_62 | 1.465 | 4.29 | 1.39 | same | same |
| RareFold | MHO_9ubf_A_67 | 2.546 | 3.92 | 1.38 | same | same |
| Boltz-2 | MHO_9iux_A_62 | 1.106 | 4.29 | -4.87 | inverted | same |
| Boltz-2 | MHO_9ubf_A_67 | 2.662 | 3.92 | -3.78 | inverted | same |
| Chai-1 | MHO_9iux_A_62 | 3.182 | 4.29 | 3.59 | same | same |
| Chai-1 | MHO_9ubf_A_67 | 3.155 | 3.92 | 3.45 | same | same |

| model | site | added-atom RMSD (Å) | signed volume, crystal ($Å^3$) | signed volume, prediction ($Å^3$) | prediction vs crystal | crystal vs CCD ideal |
| --- | --- | --- | --- | --- | --- | --- |
| AlphaFold 3 | MHO_9iux_A_62 | 0.976 | 4.29 | 4.30 | same | same |
| AlphaFold 3 | MHO_9ubf_A_67 | 2.847 | 3.92 | -4.28 | inverted | same |

**Table S20.** Post hoc (R41): oxidation sites whose modified residue has alternate conformers, scored against conformer A (main analysis) and against the closest modified conformer. Per-site rows: r41_altloc.tsv in the data package.

| model | oxidation sites with alternate conformers | catastrophic vs conformer A | rescued by another modified conformer (≤ 2 Å) | median vs conformer A (Å) | median vs closest modified conformer (Å) |
| --- | --- | --- | --- | --- | --- |
| RareFold | 8 | 8 | 0 | 2.65 | 2.55 |
| Boltz-2 | 9 | 2 | 1 | 1.25 | 1.01 |
| Chai-1 | 9 | 3 | 1 | 1.29 | 1.29 |
| AlphaFold 3 | 9 | 3 | 2 | 1.66 | 0.94 |

**Table S21.** Post hoc (R42): side-chain atoms of the unmodified amino acid (parent atoms) in the modified prediction at oxidation sites. A parent-atom RMSD above 1 Å at a catastrophic site means that declaring the modification moved the sulfur itself (χ1), not only the added oxygens.

| model | oxidation sites | catastrophic | parent atoms > 1 Å at catastrophic sites | of which already > 1 Å in the unmodified prediction | parent atoms, median at catastrophic sites (Å) | parent atoms, median at correctly placed sites (Å) |
| --- | --- | --- | --- | --- | --- | --- |
| RareFold | 28 | 23 | 19/23 | 16/19 | 2.04 | 0.21 |
| Boltz-2 | 32 | 13 | 6/13 | 3/6 | 0.61 | 0.32 |
| Chai-1 | 34 | 10 | 9/10 | 6/9 | 1.72 | 0.29 |
| AlphaFold 3 | 33 | 10 | 5/10 | 4/5 | 0.97 | 0.29 |

**Table S22.** Post hoc (R40): results by protein novelty against each model's own training cut-off. 'Same protein released before the cut-off': a PDB entry of the same UniProt entry released before the cut-off (SIFTS); otherwise the protein is new to the model, with or without a homologue of ≥ 30 % identity (RCSB sequence search). Per-site rows: r40_holdout_leakage.tsv.

| model | training cut-off | class | protein | sites (proteins) | added atoms, median (Å) | catastrophic | neighbouring canonical side chains, median (Å) |
| --- | --- | --- | --- | --- | --- | --- | --- |
| RareFold | 2021-09-30 | oxidised Cys/Met | same protein, or ≥ 90 % identical, before the cut-off | 21 (14) | 3.14 | 81 % | 2.05 |
| RareFold | 2021-09-30 | oxidised Cys/Met | homologue of 30–90 % identity only | 5 (5) | 2.18 | 80 % | 2.20 |
| RareFold | 2021-09-30 | oxidised Cys/Met | no homologue of ≥ 30 % identity | 2 (1) | 4.18 | 100 % | 2.39 |

| model | training cut-off | class | protein | sites (proteins) | added atoms, median (Å) | catastrophic | neighbouring canonical side chains, median (Å) |
|---|---|---|---|---|---|---|---|
| RareFold | 2021-09-30 | all classes | same protein, or ≥ 90 % identical, before the cut-off | 78 (28) | 4.21 | 90 % | 2.05 |
| RareFold | 2021-09-30 | all classes | homologue of 30–90 % identity only | 42 (21) | 4.90 | 90 % | 2.13 |
| RareFold | 2021-09-30 | all classes | no homologue of ≥ 30 % identity | 5 (4) | 3.96 | 80 % | 2.38 |
| Boltz-2 | 2023-06-01 | oxidised Cys/Met | same protein, or ≥ 90 % identical, before the cut-off | 25 (18) | 1.65 | 44 % | 0.20 |
| Boltz-2 | 2023-06-01 | oxidised Cys/Met | homologue of 30–90 % identity only | 6 (5) | 1.18 | 17 % | 0.29 |
| Boltz-2 | 2023-06-01 | oxidised Cys/Met | no homologue of ≥ 30 % identity | 1 (1) | 2.84 | 100 % | 0.26 |
| Boltz-2 | 2023-06-01 | all classes | same protein, or ≥ 90 % identical, before the cut-off | 92 (37) | 2.24 | 55 % | 0.21 |
| Boltz-2 | 2023-06-01 | all classes | homologue of 30–90 % identity only | 50 (25) | 2.45 | 58 % | 0.21 |
| Boltz-2 | 2023-06-01 | all classes | no homologue of ≥ 30 % identity | 8 (5) | 1.89 | 50 % | 0.24 |
| Chai-1 | 2021-01-12 | oxidised Cys/Met | same protein, or ≥ 90 % identical, before the cut-off | 23 (16) | 1.35 | 30 % | 0.24 |
| Chai-1 | 2021-01-12 | oxidised Cys/Met | homologue of 30–90 % identity only | 8 (7) | 1.54 | 38 % | 0.32 |
| Chai-1 | 2021-01-12 | oxidised Cys/Met | no homologue of ≥ 30 % identity | 3 (2) | 0.56 | 0 % | 0.23 |
| Chai-1 | 2021-01-12 | all classes | same protein, or ≥ 90 % identical, before the cut-off | 86 (32) | 1.85 | 44 % | 0.23 |
| Chai-1 | 2021-01-12 | all classes | homologue of 30–90 % identity only | 54 (28) | 1.55 | 31 % | 0.21 |
| Chai-1 | 2021-01-12 | all classes | no homologue of ≥ 30 % identity | 9 (5) | 1.31 | 22 % | 0.23 |
| AlphaFold 3 | 2021-09-30 | oxidised Cys/Met | same protein, or ≥ 90 % identical, before the cut-off | 23 (16) | 1.46 | 35 % | 0.23 |
| AlphaFold 3 | 2021-09-30 | oxidised Cys/Met | homologue of 30–90 % identity only | 7 (6) | 0.98 | 29 % | 0.25 |

| model | training cut-off | class | protein | sites (proteins) | added atoms, median (Å) | catastrophic | neighbouring canonical side chains, median (Å) |
|---|---|---|---|---|---|---|---|
| AlphaFold 3 | 2021-09-30 | oxidised Cys/Met | no homologue of ≥ 30 % identity | 3 (2) | 0.76 | 0 % | 0.23 |
| AlphaFold 3 | 2021-09-30 | all classes | same protein, or ≥ 90 % identical, before the cut-off | 86 (32) | 1.59 | 38 % | 0.22 |
| AlphaFold 3 | 2021-09-30 | all classes | homologue of 30–90 % identity only | 53 (27) | 1.67 | 40 % | 0.19 |
| AlphaFold 3 | 2021-09-30 | all classes | no homologue of ≥ 30 % identity | 10 (6) | 0.91 | 20 % | 0.26 |

**Table S23.** Post hoc (R42): catastrophic fraction at residue pLDDT ≥ 90 by class, without methyl-lysine and counting each protein once, against the matched distal canonical atoms of the same proteins (R34). Ratio with 95 % confidence interval from a UniProt-clustered bootstrap (2 000 resamples); the pre-specified R34 verdicts are in Table S14. Where a class has too few sites for a bootstrap interval, the ratio is given without one.

| model | subset | PTM catastrophic at pLDDT ≥ 90 (n) | counting each protein once (proteins) | matched canonical atoms (n) | ratio [95 % CI] |
|---|---|---|---|---|---|
| Boltz-2 | all classes | 46 % (82) | 35 % (32) | 13.0 % (1127) | 3.6 [2.60–4.60] |
| Boltz-2 | all classes without methyl-lysine | 33 % (33) | 33 % (26) | 11.9 % (538) | 2.8 [1.60–4.32] |
| Boltz-2 | oxidised Cys/Met | 33 % (24) | 32 % (19) | 14.2 % (239) | 2.3 [1.10–4.00] |
| Boltz-2 | methyl-lysine | 55 % (49) | 47 % (6) | 14.1 % (589) | 3.9 [3.05–7.88] |
| Boltz-2 | adduct | 43 % (7) | 42 % (6) | 16.9 % (89) | 2.5 [0.54–5.31] |
| Chai-1 | all classes | 25 % (56) | 21 % (46) | 5.3 % (968) | 4.7 [1.80–8.70] |
| Chai-1 | all classes without methyl-lysine | 17 % (47) | 16 % (42) | 6.6 % (486) | 2.6 [0.73–5.25] |
| Chai-1 | oxidised Cys/Met | 25 % (20) | 23 % (16) | 6.7 % (224) | 3.7 [0.60–10.20] |
| Chai-1 | methyl-lysine | 67 % (9) | 78 % (4) | 3.9 % (482) | 16.9 [7.86–49.07] |
| Chai-1 | other (LLP, PCA) | 5 % (20) | 5 % (20) | 5.5 % (145) | 0.9 [0.00–4.17] |
| Chai-1 | adduct | 50 % (4) | 50 % (4) | 9.0 % (78) | 5.6 (too few sites for an interval) |
| AlphaFold 3 | all classes | 24 % (84) | 12 % (54) | 5.9 % (965) | 4.0 [1.50–7.00] |
| AlphaFold 3 | all classes without methyl-lysine | 12 % (59) | 8 % (48) | 7.5 % (517) | 1.6 [0.37–2.98] |
| AlphaFold 3 | oxidised Cys/Met | 23 % (26) | 15 % (19) | 7.8 % (230) | 2.9 [0.70–5.30] |
| AlphaFold 3 | methyl-lysine | 52 % (25) | 46 % (6) | 4.0 % (448) | 12.9 [6.79–18.57] |
| AlphaFold 3 | other (LLP, PCA) | 0 % (21) | 0 % (21) | 4.6 % (153) | 0 (no catastrophic PTM placement) |

| model | subset | PTM catastrophic at pLDDT ≥ 90 (n) | counting each protein once (proteins) | matched canonical atoms (n) | ratio [95 % CI] |
| --- | --- | --- | --- | --- | --- |
| AlphaFold 3 | adduct | 25 % (4) | 25 % (4) | 10.5 % (76) | 2.4 (too few sites for an interval) |

**Table S23 (continued).** Matched distal canonical atoms by residue chemistry, residue pLDDT for the catastrophic fraction. Near oxidation sites (R42) and, post hoc (R43), residues whose distal atoms sit at δ (Asn, Asp, Ile, Leu), the depth of the added oxygens of oxidised cysteine, and lysine in the proteins of the methyl-lysine sites.

| model | matched distal canonical atoms | residues | median RMSD (Å) | catastrophic at pLDDT ≥ 90 (n) |
| --- | --- | --- | --- | --- |
| Boltz-2 | near oxidation sites: rigid (F, Y, W, H, I, L) | 116 | 0.29 | 6 % (100) |
| Boltz-2 | near oxidation sites: polar or flexible (R, N, D, Q, E, K, M) | 173 | 0.57 | 20 % (139) |
| Boltz-2 | near oxidation sites: methionine only | 17 | 0.34 | 25 % (16) |
| Boltz-2 | post hoc: distal atoms at δ (N, D, I, L), near oxidation sites | 118 | 0.25 | 8 % (98) |
| Boltz-2 | post hoc: lysine, near methyl-lysine sites | 51 | 1.50 | 41 % (44) |
| Chai-1 | near oxidation sites: rigid (F, Y, W, H, I, L) | 124 | 0.27 | 3 % (108) |
| Chai-1 | near oxidation sites: polar or flexible (R, N, D, Q, E, K, M) | 182 | 0.52 | 10 % (116) |
| Chai-1 | near oxidation sites: methionine only | 17 | 0.43 | 13 % (15) |
| Chai-1 | post hoc: distal atoms at δ (N, D, I, L), near oxidation sites | 124 | 0.28 | 4 % (101) |
| Chai-1 | post hoc: lysine, near methyl-lysine sites | 51 | 1.43 | 7 % (14) |
| AlphaFold 3 | near oxidation sites: rigid (F, Y, W, H, I, L) | 120 | 0.26 | 2 % (106) |
| AlphaFold 3 | near oxidation sites: polar or flexible (R, N, D, Q, E, K, M) | 177 | 0.46 | 13 % (124) |
| AlphaFold 3 | near oxidation sites: methionine only | 17 | 0.40 | 13 % (15) |
| AlphaFold 3 | post hoc: distal atoms at δ (N, D, I, L), near oxidation sites | 122 | 0.27 | 3 % (101) |
| AlphaFold 3 | post hoc: lysine, near methyl-lysine sites | 51 | 1.42 | 18 % (11) |

**Table S24.** Independent replication set (R44–R44b): every census site (code_PDB_chain_residue, chain by author identifier) with its stratum, UniProt entry, release date, resolution, relative accessibility, inclusion, backbone check in each all-atom model (incomplete: OD2 of OCS omitted by Boltz-2; not run: the 1235-residue chain exceeded Boltz-2's memory), crystal contacts within 5 Å and novelty relative to the AlphaFold 3 training cut-off (rule of Table S22).

| site | stratum | UniProt | released | resolution (Å) | relative accessibility | included | backbone check: Boltz-2 | Chai-1 | AlphaFold 3 | contacts within 5 Å | novelty vs AlphaFold 3 cut-off |
|---|---|---|---|---|---|---|---|---|---|---|---|
| CSD_8fty_G_115 | CSO+CSD (primary) | A0A7E5VY83 | 2024-01-17 | 1.95 | 0.16 | yes | fail | fail | fail | other chain | homologue 30–90 % only |
| CSD_8oih_AAA_164 | CSO+CSD (primary) | A0A8V0ZED1 | 2024-01-17 | 1.86 | 0.403 | yes | pass | pass | pass | none | same protein or ≥ 90 % identical before cut-off |
| CSD_8oih_AAA_220 | CSO+CSD (primary) | A0A8V0ZED1 | 2024-01-17 | 1.86 | 0.37 | yes | fail | fail | fail | none | same protein or ≥ 90 % identical before cut-off |
| CSD_8oih_AAA_227 | CSO+CSD (primary) | A0A8V0ZED1 | 2024-01-17 | 1.86 | 0.447 | yes | pass | pass | pass | none | same protein or ≥ 90 % identical before cut-off |
| CSD_8oih_AAA_64 | CSO+CSD (primary) | A0A8V0ZED1 | 2024-01-17 | 1.86 | 0.038 | yes | pass | pass | pass | none | same protein or ≥ 90 % identical before cut-off |
| CSD_8oih_DDD_121 | CSO+CSD (primary) | A0A8V0ZED1 | 2024-01-17 | 1.86 | 0.596 | yes | pass | pass | pass | none | same protein or ≥ 90 % identical before cut-off |
| CSD_8p0d_A_66 | CSO+CSD (primary) | P31947 | 2024-02-21 | 1.31 | 0.146 | yes | pass | pass | pass | none | same protein or ≥ 90 % identical before cut-off |
| CSD_8t71_B_119 | CSO+CSD (primary) | P01116 | 2024-02-14 | 1.8 | 0.051 | yes | pass | pass | pass | none | same protein or ≥ 90 % identical before cut-off |
| CSD_8tk3_A_122 | CSO+CSD (primary) | P51452 | 2024-08-14 | 2.0 | 0.0 | yes | pass | pass | pass | none | same protein or ≥ 90 % identical before cut-off |
| CSD_8v8m_A_170 | CSO+CSD (primary) | A0A8T0PQ54 | 2024-05-29 | 1.82 | 0.0 | yes | pass | pass | pass | ligand | same protein or ≥ 90 % identical before cut-off |
| CSD_8vb3_A_132 | CSO+CSD (primary) | A0A2S5TB63 | 2024-12-18 | 1.45 | 0.045 | yes | pass | pass | pass | none | homologue 30–90 % only |
| CSD_9ez6_A_156 | CSO+CSD (primary) | A0A6C1F1G5 | 2025-02-12 | 1.87 | 0.191 | yes | pass | pass | pass | crystal lattice only | same protein or ≥ 90 % identical before cut-off |
| CSD_9fal_A_381 | CSO+CSD (primary) | P04062 | 2024-07-03 | 1.39 | 0.006 | yes | pass | pass | pass | none | same protein or ≥ 90 % identical before cut-off |
| CSD_9fq4_A_149 | CSO+CSD (primary) | O25902 | 2025-06-25 | 1.2 | 0.0 | yes | pass | pass | pass | ligand | homologue 30–90 % only |
| CSD_9ku6_A_441 | CSO+CSD (primary) | P80025 | 2024-12-18 | 1.72 | 0.0 | yes | pass | pass | pass | none | same protein or ≥ 90 % identical before cut-off |
| CSO_8fty_E_115 | CSO+CSD (primary) | A0A7E5VY83 | 2024-01-17 | 1.95 | 0.757 | yes | fail | fail | fail | none | homologue 30–90 % only |
| CSO_8iey_A_10 | CSO+CSD (primary) | O66986 | 2024-03-20 | 2.0 | 0.255 | yes | pass | pass | pass | none | homologue 30–90 % only |

| site | stratum | UniProt | released | resolution (Å) | relative accessibility | included | backbone check: Boltz-2 | Chai-1 | AlphaFold 3 | contacts within 5 Å | novelty vs AlphaFold 3 cut-off |
| --- | --- | --- | --- | --- | --- | --- | --- | --- | --- | --- | --- |
| CSO_8oiw_AAA_220 | CSO+CSD (primary) | A0A8V0ZED1 | 2024-01-17 | 1.89 | 0.379 | yes | fail | fail | fail | none | same protein or ≥ 90 % identical before cut-off |
| CSO_8osz_A_156 | CSO+CSD (primary) | Q84G21 | 2024-05-01 | 1.26 | 0.006 | yes | pass | pass | pass | none | homologue 30–90 % only |
| CSO_8osz_A_79 | CSO+CSD (primary) | Q84G21 | 2024-05-01 | 1.26 | 0.006 | yes | pass | pass | pass | ligand | homologue 30–90 % only |
| CSO_8pzk_A_87 | CSO+CSD (primary) | A0A1U7HAP0 | 2024-01-03 | 1.8 | 0.054 | yes | pass | pass | pass | crystal lattice only | homologue 30–90 % only |
| CSO_8rbd_A_269 | CSO+CSD (primary) | P9WPB1 | 2024-12-11 | 1.5 | 0.006 | yes | pass | pass | pass | none | homologue 30–90 % only |
| CSO_8rcy_A_133 | CSO+CSD (primary) | Q9H2X3 | 2024-10-16 | 1.8 | 0.494 | yes | fail | fail | fail | crystal lattice only | same protein or ≥ 90 % identical before cut-off |
| CSO_8t2j_A_288 | CSO+CSD (primary) | O15297 | 2024-06-12 | 1.8 | 0.0 | yes | fail | fail | pass | none | homologue 30–90 % only |
| CSO_9arc_A_209 | CSO+CSD (primary) | Q73QT1 | 2024-11-27 | 1.77 | 0.115 | yes | pass | pass | pass | none | same protein or ≥ 90 % identical before cut-off |
| CSO_9c66_A_8 | CSO+CSD (primary) | Q8N8S7 | 2024-08-28 | 1.4 | 0.023 | yes | fail | fail | fail | crystal lattice only | same protein or ≥ 90 % identical before cut-off |
| CSO_9clr_A_163 | CSO+CSD (primary) | P52704 | 2024-12-18 | 1.99 | 0.079 | yes | pass | pass | pass | none | same protein or ≥ 90 % identical before cut-off |
| CSO_9fi9_A_224 | CSO+CSD (primary) | Q9H611 | 2024-10-02 | 1.727 | 0.0 | yes | pass | pass | pass | crystal lattice only | same protein or ≥ 90 % identical before cut-off |
| CSO_9frm_A_784 | CSO+CSD (primary) | P00489 | 2025-05-07 | 2.0 | 0.0 | yes | pass | pass | pass | ligand | same protein or ≥ 90 % identical before cut-off |
| CSO_9g66_A_231 | CSO+CSD (primary) | Q2K0Z2 | 2025-01-15 | 1.79 | 0.295 | yes | pass | pass | fail | none | no homologue ≥ 30 % |
| CSO_9ixc_B_86 | CSO+CSD (primary) | D2Z025 | 2024-11-20 | 1.26 | 0.0 | no: modification only in alternate conformer B or C | excluded | excluded | excluded | | |
| LLP_8ezc_B_87 | LLP (secondary) | P0A2K1 | 2024-02-14 | 1.6 | 0.056 | yes | pass | pass | pass | none | same protein or ≥ 90 % identical before cut-off |
| LLP_8ivp_A_195 | LLP (secondary) | A1TDP1 | 2024-01-24 | 1.93 | 0.0 | yes | pass | pass | pass | ligand | homologue 30–90 % only |
| LLP_8kdk_D_260 | LLP (secondary) | E9JES7 | 2024-08-14 | 1.8 | 0.035 | yes | pass | pass | pass | other chain | no homologue ≥ 30 % |
| LLP_8kdl_A_270 | LLP (secondary) | A9Y8R7 | 2024-08-14 | 1.7 | 0.025 | yes | pass | pass | pass | other chain | no homologue ≥ 30 % |
| LLP_8sf4_A_200 | LLP (secondary) | Q47ST9 | 2024-07-03 | 1.455 | 0.082 | yes | pass | pass | pass | crystal lattice only | homologue 30–90 % only |

| site | stratum | UniProt | released | resolution (Å) | relative accessibility | included | backbone check: Boltz-2 | Chai-1 | AlphaFold 3 | contacts within 5 Å | novelty vs AlphaFold 3 cut-off |
| --- | --- | --- | --- | --- | --- | --- | --- | --- | --- | --- | --- |
| LLP_8srv_A_54 | LLP (secondary) | Q2G0Q8 | 2024-11-13 | 1.32 | 0.0 | yes | pass | pass | pass | other chain | homologue 30–90 % only |
| LLP_8vr3_A_187 | LLP (secondary) | Q1QD52 | 2024-01-31 | 2.0 | 0.116 | yes | pass | pass | pass | crystal lattice only | homologue 30–90 % only |
| LLP_9bfo_A_202 | LLP (secondary) | P54687 | 2025-06-11 | 1.663 | 0.035 | yes | pass | pass | pass | none | same protein or ≥ 90 % identical before cut-off |
| LLP_9cen_A_255 | LLP (secondary) | A0ABV1U1E9 | 2024-09-25 | 1.8 | 0.014 | yes | pass | pass | pass | none | same protein or ≥ 90 % identical before cut-off |
| LLP_9cf4_A_290 | LLP (secondary) | Q1QTY7 | 2025-03-12 | 1.499 | 0.0 | yes | pass | pass | pass | other chain | homologue 30–90 % only |
| LLP_9cg8_A_269 | LLP (secondary) | K4FW35 | 2024-10-16 | 1.9 | 0.207 | yes | pass | pass | pass | other chain | same protein or ≥ 90 % identical before cut-off |
| LLP_9cgs_A_44 | LLP (secondary) | Q95460 | 2024-11-27 | 2.0 | 0.009 | yes | pass | pass | pass | other chain | same protein or ≥ 90 % identical before cut-off |
| LLP_9d2q_A_81 | LLP (secondary) | P04968 | 2025-04-09 | 1.87 | 0.0 | yes | pass | pass | pass | none | same protein or ≥ 90 % identical before cut-off |
| LLP_9eaf_A_43 | LLP (secondary) | A7VSG2 | 2025-02-12 | 1.41 | 0.0 | yes | pass | pass | pass | ligand, other chain | homologue 30–90 % only |
| LLP_9ijl_A_193 | LLP (secondary) | A0AAV2WF13 | 2024-12-25 | 1.6 | 0.0 | yes | pass | pass | pass | none | homologue 30–90 % only |
| LLP_9ive_A_193 | LLP (secondary) | V5X927 | 2024-12-25 | 1.93 | 0.0 | yes | pass | pass | pass | ligand | homologue 30–90 % only |
| LLP_9iz5_A_202 | LLP (secondary) | Q9X0Z7 | 2025-01-15 | 1.7 | 0.0 | yes | pass | pass | pass | other chain | homologue 30–90 % only |
| LLP_9j0v_A_137 | LLP (secondary) | K0NPP0 | 2024-09-18 | 1.79 | 0.0 | yes | fail | pass | fail | none | homologue 30–90 % only |
| LLP_9j2k_A_286 | LLP (secondary) | Q9I6J2 | 2025-06-04 | 1.76 | 0.0 | yes | pass | pass | pass | ligand, other chain | homologue 30–90 % only |
| LLP_9j3u_A_257 | LLP (secondary) | J7TAF3 | 2025-04-23 | 1.83 | 0.011 | yes | pass | pass | pass | other chain | same protein or ≥ 90 % identical before cut-off |
| LLP_9jqf_A_41 | LLP (secondary) | A0A5Z1H273 | 2024-11-06 | 1.7 | 0.0 | yes | pass | pass | pass | none | no homologue ≥ 30 % |
| LLP_9kau_A_230 | LLP (secondary) | A0A9X7GT53 | 2024-11-20 | 1.88 | 0.094 | yes | pass | pass | pass | ligand, other chain | same protein or ≥ 90 % identical before cut-off |
| OCS_8jcs_A_152 | OCS (secondary) | A0A0A0Q2K8 | 2024-05-22 | 1.25 | 0.0 | yes | incomplete (OD2 omitted) | pass | pass | none | homologue 30–90 % only |
| OCS_8qjz_A_12 | OCS (secondary) | A0A066QL39 | 2024-04-17 | 1.35 | 0.225 | no: modification only in alternate conformer B or C | excluded | excluded | excluded | | |

| site | stratum | UniProt | released | resolution (Å) | relative accessibility | included | backbone check: Boltz-2 | Chai-1 | AlphaFold 3 | contacts within 5 Å | novelty vs AlphaFold 3 cut-off |
|---|---|---|---|---|---|---|---|---|---|---|---|
| OCS_8qz5_A_242 | OCS (secondary) | P01009 | 2024-11-06 | 1.69 | 0.212 | yes | incomplete (OD2 omitted) | pass | pass | crystal lattice only | same protein or ≥ 90 % identical before cut-off |
| OCS_8u33_A_95 | OCS (secondary) | Q9SZU7 | 2024-09-18 | 1.51 | 0.0 | yes | incomplete (OD2 omitted) | pass | pass | ligand | same protein or ≥ 90 % identical before cut-off |
| OCS_8x0q_A_313 | OCS (secondary) | Q02321 | 2024-11-20 | 1.0 | 0.0 | yes | incomplete (OD2 omitted) | pass | pass | none | same protein or ≥ 90 % identical before cut-off |
| OCS_8yep_A_94 | OCS (secondary) | A0A1I3YTB1 | 2025-01-01 | 1.8 | 0.096 | yes | incomplete (OD2 omitted) | pass | pass | none | homologue 30–90 % only |
| OCS_9bwa_A_2 | OCS (secondary) | Q6ICL3 | 2025-04-30 | 1.7 | 0.065 | yes | incomplete (OD2 omitted) | pass | pass | none | no homologue ≥ 30 % |
| OCS_9c34_A_1208 | OCS (secondary) | F7X6I3 | 2025-06-04 | 1.88 | 0.117 | yes | not run (memory) | pass | pass | none | same protein or ≥ 90 % identical before cut-off |
| OCS_9cfj_A_130 | OCS (secondary) | K4I6L4 | 2024-09-18 | 1.44 | 0.006 | yes | incomplete (OD2 omitted) | pass | pass | ligand | homologue 30–90 % only |
| OCS_9ez4_A_156 | OCS (secondary) | A0A6C1F1G5 | 2025-02-12 | 1.8 | 0.114 | yes | incomplete (OD2 omitted) | pass | pass | none | same protein or ≥ 90 % identical before cut-off |

**Table S25.** Replication verdict by the pre-set rule (R44b) for the primary CSO+CSD stratum, its pre-specified sensitivity analyses and the secondary OCS and LLP strata. Sensitivity rows for one code use that code's oracle. d: added-atom RMSD minus the median RMSD of matched distal canonical neighbours. The pre-set identity measure (identical positions over the shorter chain, global alignment) inflates identity against a 38-residue peptide and a 1189-residue chain of the primary set; the post hoc row uses identical positions over aligned columns, by which three proteins are ≥ 40 % identical to a primary protein. The two LLP entries with identical sequences are counted as one protein. The pre-2024 LLP library (the 120 best-resolved conformations, not clustered) is dominated by one rotamer, which raises the LLP oracle of this set.

| stratum / analysis | model | sites (proteins) | added atoms, site median (Å) | added atoms, UniProt median (Å) | 2 × oracle (Å) | neighbours (whole side chain), UniProt median (Å) | d, median [95 % CI] (Å) | > 2 Å, % [95 % CI] | verdict (pre-set rule) |
|---|---|---|---|---|---|---|---|---|---|
| CSO+CSD (primary stratum) — primary | Boltz-2 | 23 (19) | 1.48 | 1.45 | 1.19 | 0.25 | +1.25 [+0.68, +1.37] | 26 [11–43] | partial-A — (ii) not met: AlphaFold 3 |
| CSO+CSD (primary stratum) — primary | Chai-1 | 23 (19) | 1.41 | 1.41 | 1.19 | 0.21 | +0.82 [+0.35, +1.46] | 22 [5–44] | |
| CSO+CSD (primary stratum) — primary | AlphaFold 3 | 23 (19) | 0.97 | 1.00 | 1.19 | 0.22 | +0.51 [+0.25, +1.10] | 17 [5–30] | |
| CSO+CSD (primary stratum) — sensitivity: sites common to all three models | Boltz-2 | 22 (18) | 1.47 | 1.45 | 1.19 | 0.24 | +1.22 [+0.67, +1.34] | 23 [8–38] | partial-A — (ii) not met: AlphaFold 3 |
| CSO+CSD (primary stratum) — sensitivity: sites common to all three models | Chai-1 | 22 (18) | 1.40 | 1.36 | 1.19 | 0.22 | +0.63 [+0.33, +1.46] | 18 [0–40] | |

| stratum / analysis | model | sites (proteins) | added atoms, site median (Å) | added atoms, UniProt median (Å) | 2 × oracle (Å) | neighbours (whole side chain), UniProt median (Å) | d, median [95 % CI] (Å) | > 2 Å, % [95 % CI] | verdict (pre-set rule) |
|---|---|---|---|---|---|---|---|---|---|
| CSO+CSD (primary stratum) — sensitivity: sites common to all three models | AlphaFold 3 | 22 (18) | 0.98 | 1.15 | 1.19 | 0.21 | +0.56 [+0.23, +1.19] | 18 [5–32] | |
| CSO+CSD (primary stratum) — sensitivity: buried only (RSA < 0.20) | Boltz-2 | 18 (17) | 1.45 | 1.44 | 1.19 | 0.24 | +1.26 [+0.62, +1.37] | 22 [6–41] | partial-A — (ii) not met: AlphaFold 3 |
| CSO+CSD (primary stratum) — sensitivity: buried only (RSA < 0.20) | Chai-1 | 18 (17) | 1.47 | 1.41 | 1.19 | 0.21 | +1.23 [+0.33, +1.57] | 22 [0–45] | |
| CSO+CSD (primary stratum) — sensitivity: buried only (RSA < 0.20) | AlphaFold 3 | 19 (18) | 1.00 | 1.15 | 1.19 | 0.24 | +0.60 [+0.25, +1.40] | 21 [6–39] | |
| CSO+CSD (primary stratum) — sensitivity: CSD only (CSD oracle) | Boltz-2 | 13 (10) | 1.45 | 1.45 | 1.44 | 0.13 | +1.20 [+0.70, +1.30] | 15 [0–31] | partial-A — (ii) not met: Chai-1, AlphaFold 3 |
| CSO+CSD (primary stratum) — sensitivity: CSD only (CSD oracle) | Chai-1 | 13 (10) | 1.23 | 1.20 | 1.44 | 0.15 | +0.35 [+0.20, +1.28] | 8 [0–30] | |
| CSO+CSD (primary stratum) — sensitivity: CSD only (CSD oracle) | AlphaFold 3 | 13 (10) | 0.97 | 0.90 | 1.44 | 0.15 | +0.51 [+0.25, +0.81] | 8 [0–16] | |
| CSO+CSD (primary stratum) — sensitivity: CSO only (CSO oracle) | Boltz-2 | 10 (9) | 1.76 | 1.75 | 0.96 | 0.27 | +1.34 [+0.55, +2.46] | 40 [11–67] | inconclusive (< 10 proteins in at least one model) |
| CSO+CSD (primary stratum) — sensitivity: CSO only (CSO oracle) | Chai-1 | 10 (9) | 1.87 | 1.75 | 0.96 | 0.30 | +1.41 [+0.35, +1.93] | 40 [0–73] | |
| CSO+CSD (primary stratum) — sensitivity: CSO only (CSO oracle) | AlphaFold 3 | 10 (9) | 1.24 | 1.50 | 0.96 | 0.28 | +0.82 [+0.11, +1.62] | 30 [0–56] | |
| CSO+CSD (primary stratum) — sensitivity: < 40 % identity to primary oxidation proteins (pre-set measure: identical / shorter chain) | Boltz-2 | 10 (7) | 1.68 | 1.75 | 1.19 | 0.24 | +1.32 [+1.10, +2.93] | 30 [10–57] | inconclusive (< 10 proteins in at least one model) |
| CSO+CSD (primary stratum) — sensitivity: < 40 % identity to primary oxidation proteins (pre-set measure: identical / shorter chain) | Chai-1 | 10 (7) | 1.45 | 1.64 | 1.19 | 0.23 | +1.02 [+0.35, +1.92] | 20 [0–57] | |
| CSO+CSD (primary stratum) — sensitivity: < 40 % identity to primary oxidation proteins (pre-set measure: identical / shorter chain) | AlphaFold 3 | 11 (8) | 1.30 | 1.34 | 1.19 | 0.25 | +0.78 [+0.25, +1.62] | 18 [0–38] | |
| CSO+CSD (primary stratum) — post hoc: < 40 % identity to primary oxidation proteins (identical / aligned columns) | Boltz-2 | 20 (16) | 1.49 | 1.48 | 1.19 | 0.24 | +1.26 [+0.68, +1.37] | 25 [9–42] | replicated |
| CSO+CSD (primary stratum) — post hoc: < 40 % identity to primary oxidation proteins (identical / aligned columns) | Chai-1 | 20 (16) | 1.45 | 1.47 | 1.19 | 0.22 | +1.02 [+0.35, +1.52] | 20 [0–44] | |

| stratum / analysis | model | sites (proteins) | added atoms, site median (Å) | added atoms, UniProt median (Å) | 2 × oracle (Å) | neighbours (whole side chain), UniProt median (Å) | d, median [95 % CI] (Å) | > 2 Å, % [95 % CI] | verdict (pre-set rule) |
|---|---|---|---|---|---|---|---|---|---|
| CSO+CSD (primary stratum) — post hoc: < 40 % identity to primary oxidation proteins (identical / aligned columns) | AlphaFold 3 | 21 (17) | 0.97 | 1.30 | 1.19 | 0.22 | +0.60 [+0.25, +1.28] | 19 [5–33] | |
| OCS (secondary) — all sites | Boltz-2 | 0 | — | — | 0.51 | — | — | — | |
| OCS (secondary) — all sites | Chai-1 | 9 (9) | 0.61 | 0.61 | 0.51 | 0.19 | +0.35 [+0.18, +0.98] | 11 [0–33] | |
| OCS (secondary) — all sites | AlphaFold 3 | 9 (9) | 0.72 | 0.72 | 0.51 | 0.17 | +0.45 [-0.03, +1.05] | 11 [0–33] | |
| LLP (secondary) — all sites | Boltz-2 | 21 (20) | 4.85 | 4.83 | 2.60 | 0.19 | +4.35 [+3.97, +4.82] | 100 [100–100] | |
| LLP (secondary) — all sites | Chai-1 | 22 (21) | 1.11 | 1.12 | 2.60 | 0.20 | +0.62 [+0.25, +0.87] | 9 [0–23] | |
| LLP (secondary) — all sites | AlphaFold 3 | 21 (20) | 0.67 | 0.68 | 2.60 | 0.21 | +0.37 [+0.22, +0.48] | 5 [0–15] | |

**Table S26.** Primary, replication and pooled sets, reported beside and never instead of the separate results: catastrophic fraction with UniProt-clustered 95 % CI, and the rate of catastrophic placements at pLDDT ≥ 90 against matched distal canonical atoms (rule R34b). Pooled A includes the replication's OCS sites, which Boltz-2 lacks (OD2 omitted); pooled B combines all primary oxidation sites with the replication's CSO and CSD sites, the same strata for all three models; pooled C uses CSO and CSD only in both sets.

| set | model | sites (proteins) | > 2 Å, % [95 % CI] | pLDDT ≥ 90: PTM > 2 Å, % (n) | pLDDT ≥ 90: matched distal canonical > 2 Å, % (n) | ratio [95 % CI] |
|---|---|---|---|---|---|---|
| primary: all oxidised Cys/Met | Boltz-2 | 32 (24) | 41 [23–58] | 33 (24) | 14.2 (239) | 2.34 [1.06, 3.95] |
| primary: all oxidised Cys/Met | Chai-1 | 34 (25) | 29 [14–44] | 25 (20) | 6.7 (224) | 3.73 [0.61, 10.24] |
| primary: all oxidised Cys/Met | AlphaFold 3 | 33 (24) | 30 [14–45] | 23 (26) | 7.8 (230) | 2.95 [0.70, 5.31] |
| replication: CSO+CSD | Boltz-2 | 23 (19) | 26 [11–43] | 28 (18) | 12.6 (190) | 2.20 [0.72, 4.68] |
| replication: CSO+CSD | Chai-1 | 23 (19) | 22 [5–44] | 23 (13) | 7.0 (158) | 3.31 [0.00, 8.73] |
| replication: CSO+CSD | AlphaFold 3 | 23 (19) | 17 [5–30] | 16 (19) | 8.2 (171) | 1.93 [0.00, 4.88] |
| replication: all oxidised Cys/Met | Boltz-2 | 23 (19) | 26 [11–43] | 28 (18) | 12.6 (190) | 2.20 [0.72, 4.68] |
| replication: all oxidised Cys/Met | Chai-1 | 32 (27) | 19 [5–36] | 21 (14) | 5.5 (217) | 3.87 [0.00, 10.48] |
| replication: all oxidised Cys/Met | AlphaFold 3 | 32 (27) | 16 [4–28] | 15 (27) | 6.5 (231) | 2.28 [0.56, 5.91] |
| pooled A: all oxidised Cys/Met in both sets | Boltz-2 | 55 (43) | 35 [22–47] | 31 (42) | 13.5 (429) | 2.29 [1.32, 3.57] |
| pooled A: all oxidised Cys/Met in both sets | Chai-1 | 66 (52) | 24 [13–36] | 24 (34) | 6.1 (441) | 3.84 [1.37, 8.13] |
| pooled A: all oxidised Cys/Met in both sets | AlphaFold 3 | 65 (51) | 23 [13–33] | 19 (53) | 7.2 (461) | 2.64 [1.18, 4.46] |
| pooled B: primary all oxidised + replication CSO+CSD | Boltz-2 | 55 (43) | 35 [22–47] | 31 (42) | 13.5 (429) | 2.29 [1.32, 3.57] |
| pooled B: primary all oxidised + replication CSO+CSD | Chai-1 | 57 (44) | 26 [15–39] | 24 (33) | 6.8 (382) | 3.56 [1.18, 7.41] |

| set | model | sites (proteins) | > 2 Å, % [95 % CI] | pLDDT ≥ 90: PTM > 2 Å, % (n) | pLDDT ≥ 90: matched distal canonical > 2 Å, % (n) | ratio [95 % CI] |
| --- | --- | --- | --- | --- | --- | --- |
| pooled B: primary all oxidised + replication CSO+CSD | AlphaFold 3 | 56 (43) | 25 [14–36] | 20 (45) | 8.0 (401) | 2.51 [1.11, 4.26] |
| pooled C: CSO+CSD in both sets | Boltz-2 | 53 (41) | 34 [22–47] | 29 (41) | 13.0 (416) | 2.25 [1.20, 3.51] |
| pooled C: CSO+CSD in both sets | Chai-1 | 53 (41) | 25 [12–38] | 22 (32) | 7.3 (357) | 3.00 [0.81, 6.36] |
| pooled C: CSO+CSD in both sets | AlphaFold 3 | 53 (41) | 25 [13–36] | 19 (42) | 8.2 (379) | 2.33 [0.97, 4.11] |

**Table S27.** Replication set, descriptive controls on CSO+CSD sites: protein novelty against each model's training cut-off, crystal contacts, electron density at catastrophic placements, alternate conformers, and the covalent geometry of pyridoxal-lysine.

| control | Boltz-2 | Chai-1 | AlphaFold 3 | note |
| --- | --- | --- | --- | --- |
| novelty vs the model's training cut-off: same protein or ≥ 90 % identical before cut-off | 20 | 19 | 19 | verified CSO+CSD sites; rule of Table S22 |
| novelty vs the model's training cut-off: homologue 30–90 % only | 10 | 10 | 10 | verified CSO+CSD sites; rule of Table S22 |
| novelty vs the model's training cut-off: no homologue ≥ 30 % | 0 | 1 | 1 | verified CSO+CSD sites; rule of Table S22 |
| contacts within 5 Å: none — catastrophic / sites | 6/16 | 4/16 | 2/16 | sites passing the backbone check; rule of Table S5 |
| contacts within 5 Å: crystal lattice only — catastrophic / sites | 0/3 | 0/3 | 1/3 | sites passing the backbone check; rule of Table S5 |
| contacts within 5 Å: ligand — catastrophic / sites | 0/4 | 1/4 | 1/4 | sites passing the backbone check; rule of Table S5 |
| electron density: catastrophic placements | 6 | 5 | 4 | PDBe 2mFo−DFc and mFo−DFc maps; rule of Table S15 |
| deposited atoms supported, predicted atoms not | 4 | 3 | 4 | |
| predicted atoms supported (mFo−DFc ≥ +3σ) | 0 | 0 | 0 | |
| alternate conformers: sites / catastrophic placements rescued by the closest conformer | 5 / 1 | 5 / 1 | 5 / 1 | rule of Table S20 |
| pyridoxal-lysine (all 22 verified LLP sites): bond > 0.3 Å off / C2 methyl detached | 21 of 22 / 3 | 0 of 22 / 0 | 0 of 22 / 0 | crystal median bond lengths as reference |

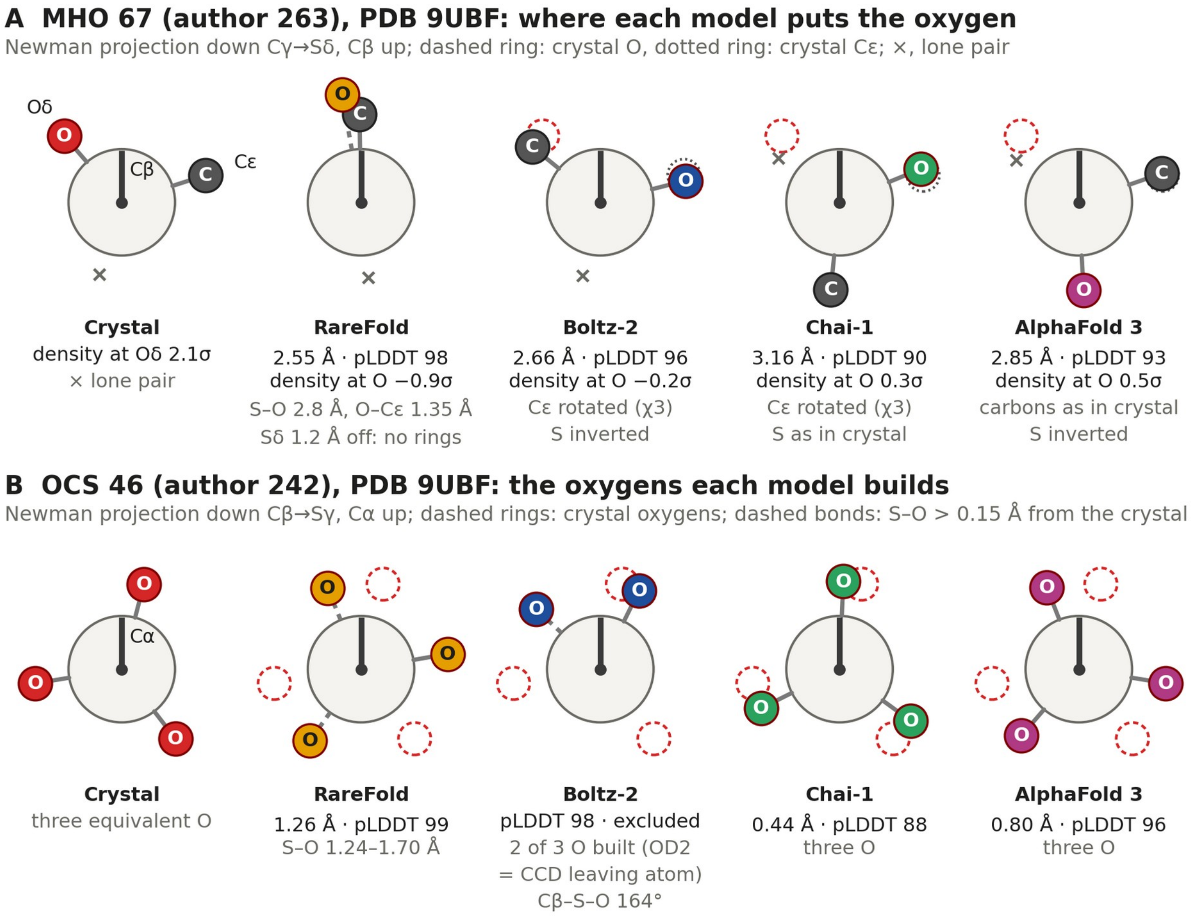


**Figure S1.** Newman projections of the two sites of main-text Figure 3, each structure in its own frame. (A) MHO 67, PDB 9UBF, viewed down Cγ–Sδ (Cβ up): the crystal and each model's top-ranked prediction; open rings, crystal Oδ (dashed) and Cε (dotted); cross, sulfur lone pair; below each, added-atom RMSD, residue pLDDT and the 2mFo−DFc density at the predicted oxygen after superposition of the ±5-residue backbone window. Boltz-2 and AlphaFold 3 invert the sulfur (Table S19), AlphaFold 3 with the carbons of the crystal; RareFold places the oxygen 2.8 Å from the sulfur and 1.35 Å from Cε (dashed bond) and its Sδ 1.2 Å from the crystal position, so no crystal rings are drawn for it. (B) OCS 46, PDB 9UBF, viewed down Cβ–Sγ (Cα up), crystal oxygens as dashed rings; dashed bonds, S–O lengths more than 0.15 Å from the crystal. Boltz-2 builds two of the three oxygens, with a distorted sulfur (Cβ–S–O 164°).

### Deviations from the pre-specified analysis plan

Atom-completeness rule (R17c) applied late. The rule excluding codes whose added atoms are not all built was not applied to two Boltz-2 OCS sites in the first analysis; it was found during the line-by-line translation of the rules for Table S10 and then applied in every main-claim script.

Consequence for the sampling rule (R20). With R17c applied, the Boltz-2 median changed by −0.47 Å between one and five diffusion samples on the same 32 sites (pre-set threshold 0.30 Å), so by its own terms the five-sample result enters the main table. Before any further prediction, a new rule (R29) ran Boltz-2, Chai-1 and AlphaFold 3 with five samples each and analysed each model's own top-ranked sample. One-sample results are in Table S8.

Clarification written before the five-sample results existed (R29): the neighbouring-canonical control is measured in the same modified prediction; parent atoms and the related rule R6d use the one-sample unmodified prediction.

R30a amendment, written before the all-class measurement after a critique of the plan: a class needs at least five proteins, and class medians are also reported with each UniProt entry counted once.

Technical adjustments without change of model, weights or settings: AlphaFold 3 query row set to the CCD parent (E) at pyroglutamate positions; Chai-1 run with a host-overflow allocator for one 1189-residue chain and, on 12 GB cards, for eight further sites.

Corrections after an external review of the preprint (2026-12-02). (i) The unmodified-parent inputs of Boltz-2, Chai-1 and AlphaFold 3 removed the first residue of the target's code instead of the target in chains with several such residues (72 sites, 7 oxidised); the parent-atom columns of those sites had been left empty, not filled with wrong values. The 86 affected predictions were repeated with the correct input (scripts p4, p9, p13; the 1189-residue chain with the host-overflow allocator). (ii) The R18 backbone check had been computed on the unmodified prediction; it is now computed on the prediction being scored (R18 in Table S10, with both counts). Main all-atom results are unchanged; RareFold has 28 instead of 29 oxidation sites. Post hoc analyses R40-R42 are in Tables S5 (continued) and S20-S23.

Site filters listed in the plan but not implemented (found 2026-11-25, before submission). The plan of 2026-11-21 listed occupancy 1.0 at the modified residue, residue B-factor below twice the structure median and chains of at most 800 residues as site filters. When the site list was rebuilt from the full hold-out (2026-11-22), only resolution, release date, tier-3 leakage, one representative per UniProt site and target verification were implemented. In the 173 sites, 14 have heavy-atom occupancy below 1.0 in the conformer used (alternate conformers, conformer A as reference), 3 have B-factors at least twice the structure median and 2 lie on a chain of 1189 residues. The main analysis is kept on all sites; restricted to sites meeting all three filters, every oxidised Cys/Met verdict is unchanged (Table S13).

Analyses added after an internal review of the complete draft (2026-11-25): R34 matched distal control, R35 electron density, R36 atom-level confidence, R37 four additional seeds and R38 annotated origin of the oxidation sites. Each rule, with its decision criterion, was committed to the dated plan before the analysis was run (Table S10); results are in Tables S14–S19. The additional Chai-1 seeds were run on several GPUs; one card (RTX 3090 Ti) failed with a PCIe bus error during the run, and every prediction started on it was discarded and recomputed on another card.

Corrections after an independent reading of the final draft (2026-12-02). (i) The phosphate oxygens of pyridoxal-lysine (LLP) had not been permuted as symmetry-equivalent, although the Methods list phosphate groups. (ii) Per-code floor, oracle and guess values had taken the upper of the two middle values instead of the median for even counts. (iii) The rotamer baseline had been evaluated on an earlier list of 212 post-cutoff sites, 49 of them in the final set, instead of the 176 hold-out sites, which left methionine sulfoxide and pyroglutamate without a baseline. All three were corrected and every analysis re-run (scripts/review25/post_reanalysis.sh): the oxidation floor and oracle are unchanged (0.32 and 0.41 Å), the model-free guess moves from 4.17 to 4.37 Å, the medians of the 'other' class fall for Chai-1 and AlphaFold 3 (Table S6), and no verdict changes. The skill score S is reported only where the guess lies further from the oracle than the noise floor of the code, which at the time excluded methionine sulfoxide (guess 1.16 Å, oracle 1.09 Å) and the single acetyl-lysine site; after the rotamer-library correction of 2026-12-03 the MHO oracle is 0.53 Å and S is defined for it. Post hoc analyses added after this reading (R43) are in Tables S3 (note), S5 (continued), S10 and S23 (continued).

Corrections while preparing the replication set (2026-12-03). (i) The census matched chains to SIFTS by label rather than author identifier; this admitted three sites already modified before the cut-off (SEP_9gg7_C_7, MLZ_8ye8_C_7, CME_31df_A_91); CME_31df_A_91 had entered the analyses of all four models and MLZ_8ye8_C_7 that of RareFold, and all three are now excluded. One noise-floor pair whose backbone windows coincide exactly (0.0 Å; a PCA pair) is dropped by the backbone filter through a coding slip, leaving 1 863 pairs; including it changes no value at the reported precision (PCA floor 0.18 Å). (ii) Solvent accessibility was looked up by the site's label number among author-numbered residues, so where the two numberings differ it came from the wrong residue; it is now mapped explicitly from the label to the author residue number, and two oxidation sites change burial class. (iii) The rotamer library looked up entries by label chain, omitting about a third of the CSO library; the modal CSO rotamer changes from t to g+ and the oxidation model-free guess from 4.37 to 2.52 Å, the oracle from 0.41 to 0.40 Å. No verdict changed except the descriptive adduct entry of Table 2.

Replication set (R44–R44b), written before any prediction and amended twice before the full run after a preflight and two external reviews of the design (Table S10). After the full run an external setup audit without access to the results found no error in the runs and three small errors in the analysis (residue matching for solvent accessibility, the labelling of a partial verdict, and the oracle used for single-code sensitivity rows). The result tables were opened on the authors' decision while this audit was still running and before a reporting rule had been formally agreed, and were locked again until it finished; its corrections were then applied whatever their direction (one sensitivity analysis moved from replicated to partial) before the results were reported in full (main text Section 2.5, Tables S24–S27). A post hoc identity measure was added after a review of the draft (Table S25).

R32, observed after measurement: the UniProt criterion was uninformative because all annotations found are PDB-derived (ECO:0007829). The verdict is reported as specified (1/6 proteins chemical), and the interpretation in the main text is made more conservative (no biological claim for the methyl-lysine class).
